# Leukocytes trigger activation of fibroblasts to remodel the extracellular matrix in the regeneration of the zebrafish larval tail fin

**DOI:** 10.64898/2026.12.03.771097

**Authors:** S Potluri, T Savy, I Colin, G Lutfalla, M Frain, N Peyriéras

## Abstract

Regeneration is a response that involves the recruitment of immune cells, activation of cells at the site of injury and remodeling of the extracellular matrix. The zebrafish larval tail fin regenerates within 3 days post amputation (dpa). We monitored the entire process and accompanying changes in cell dynamics by 3D+time 2-photon imaging. Macrophages and neutrophils evolve from a pro-inflammatory to an anti-inflammatory state characterized by their distinct behavior. Secretion of TGFβ by macrophages initiates the expression of plasminogen activator inhibitor-1 (PAI-1) and α-smooth muscle actin (αSMA) in fibroblasts by 6hpa. A GFP reporter of PAI-1 expression marks TGFβ-activated fibroblasts. PAI-1:GFP^+^ cells transiently express Periostinb, necessary for regeneration. PAI-1:GFP^+^ fibroblasts show limited proliferation. The cellular supply required for reconstruction comes from the neighborhood of PAI-1:GFP^+^ fibroblasts. PAI-1:GFP^+^ fibroblasts migrate towards the tip of the tail fin, coincident with remodeling of the extracellular matrix. The texture of the ECM evolves from a punctate to a fibrillar network along the different phases of regeneration.

Our results show coordinated intercellular communication as part of regeneration. TGFβ signaling is upstream of the activation of fibroblasts, which synthesize ECM components and regulate the proteolytic activity that is involved in remodeling of the ECM. We define five sequential episodes based on cell dynamics and their molecular activities: 1. Recruitment of leukocytes; 2. Activation by TGFβ of a sub-population of fibroblasts; 3. Cell proliferation; 4. Remodeling of the ECM, and 5. Completion of regeneration.

## Introduction

Tissue regeneration is necessary for homeostasis and organismal integrity. The capacity of regeneration varies across the animal kingdom. Axolotls can regenerate entire limbs, while mammalian regeneration is more limited ^1,2^. The variability in regenerative potential correlates with the complexity of the species and depends on the characteristics of its immune system ^3–5^.

Zebrafish (*Danio rerio*) have greater regenerative potential than mammalian species. After injury they can regenerate a functional retina, heart, spinal cord and caudal tail fin ^6,7^. The characterization of such regeneration may help develop strategies to treat traumatic injuries, fibrosis and cancer.

Immune cells are recruited by the release of DAMPs at the site of injury. Neutrophils clear debris and limit pathogen invasion ^8–10^. Macrophages are also recruited to the site of injury. Macrophages in their inflammatory state release cytokines such as TNFα, clear debris and dying cells and induce the breakdown of the ECM ^11,12^. Later, they switch to an anti-inflammatory/fibrotic state and release factors such as TGFβ that initiate reconstruction ^13^. Anti-inflammatory macrophages trigger fibroblast activation, proliferation and recruitment to repair the damaged tissue ^14^.

Fibroblasts are the major cellular components of connective tissue, essential for regeneration. They secrete and remodel the extracellular matrix (ECM) during regeneration ^15^. Fibroblasts sense the environment and trigger regeneration in case of damage. Upon injury, fibroblasts release molecules that constitute damage-associated molecular patterns (DAMPS). These include chemokines, heat shock proteins and histones, which then trigger the recruitment of immune cells ^16–18^. Fibroblasts are activated transiently to ensure complete regeneration ^15,19^. Chronic activation of fibroblasts leads to a state of fibrosis and compromises normal function.

Regeneration involves different populations of fibroblasts, each with specific functions ^20–23^. In mice and zebrafish, fibroblasts transition to αSMA^+^ myofibroblasts and build the tissue matrix ^24–27^. Depletion of αSMA^+^ myofibroblasts can either improve or impair regeneration, depending on the type of injury and model studied ^28–30^. αSMA^+^ myofibroblasts self-organize into an internal compartment surrounded by an external αSMA^-^ cell population with less contractile capabilities in the response to foreign bodies ^31^.

Leukocyte dynamics in zebrafish have been studied over short periods of observation due to a variety of limitations in microscopy techniques. Limited availability of suitable fluorescent staining protocols, limited spatiotemporal resolution, sensitivity, depth of observation, size of the field of view, as well as the impact of phototoxicity are responsible for these shortcomings ^32,33^. We here expand on existing knowledge of leukocyte dynamics during regeneration of the zebrafish larval tail fin. We highlight their essential role in regeneration and intercellular communication. The dynamic behavior of fibroblasts, their activation/differentiation and subsequent changes in behavior have not been previously characterized.

Activated cells are responsible for construction of the ECM, a dynamic bioactive tissue component. Composition and texture of the ECM affect cell state, and in turn the outcome of regeneration ^34–36^. Cells that express ECM components like col1a2 and col12a1b are essential for regeneration ^26,37^. ECM composition differs between healthy and regenerating tissue ^38^. How expression of ECM components is controlled and how its texture evolves during regeneration has not been previously characterized.

We hypothesize that the spatiotemporal dynamics of leukocytes and their interaction with fibroblasts paves distinct phases of regeneration. The integration of cell function with the sequence of signaling activities, molecular markers, synthesis of ECM components and changes in ECM texture should provide a comprehensive phenomenology of regeneration.

We use amputation of the zebrafish larval caudal tail fin at 2 days post fertilization (dpf) as a model to study regeneration. Using 3D+time 2-photon point laser scanning microscopy, loss of function experiments, immunohistochemistry, RNA labelling, transgenic reporter lines and stimulated emission depletion microscopy (STED) microscopy, we define five phases of regeneration, based on leukocyte and fibroblast dynamics, RNA and protein expression profiles and texture of the ECM.

We show that leukocyte activity is dynamic and changes throughout regeneration. Macrophages interact with resident cells via TGFβ, and initiate their differentiation into PAI-1^+^ myofibroblasts. Myofibroblasts express components that remodel the ECM, such as PAI-1 and prolyl-4-hydroxylase beta (P4Hβ). They secrete the ECM components *periostinb* and *col12a1b* to rebuild the damaged tissue. Myofibroblasts then spread and migrate towards the tip of the tail fin. Secretion of ECM components precedes cell migration. The texture of the ECM evolves during regeneration, subsequent to TGFβ signaling and cell migration. Its texture progresses from a punctate to a fibrillar architecture. We detect the presence of certain ECM structures such as tubular manifestations exclusively in regenerated tissue and not in unamputated tissue. We thus provide a comprehensive survey of the spatiotemporal changes in leukocytes, fibroblasts and ECM during different phases of regeneration.

## Results

### Leukocyte dynamics at the site of injury indicate different phases in regeneration

The tail fin was amputated at 2dpf (**Fig. 1A**). Leukocyte dynamics were captured for 3 days thereafter by 3D+time 2-photon laser scanning microscopy in transgenic zebrafish larvae, marked with fluorescent reporters Tg(Lys:DsRed); Tg(MPEG:GFP-CAAX). Neutrophils are DsRed^+^ while macrophages are GFP^+^. They were detected and tracked (see methods) to assess their behavior throughout regeneration, which takes ∼ 3 days. Neutrophils and macrophages behaved differently in terms of number, time of arrival, persistence on site and speed of migration (**Fig. 1B-1D, movie S1-S6)**.

**Figure 1:**
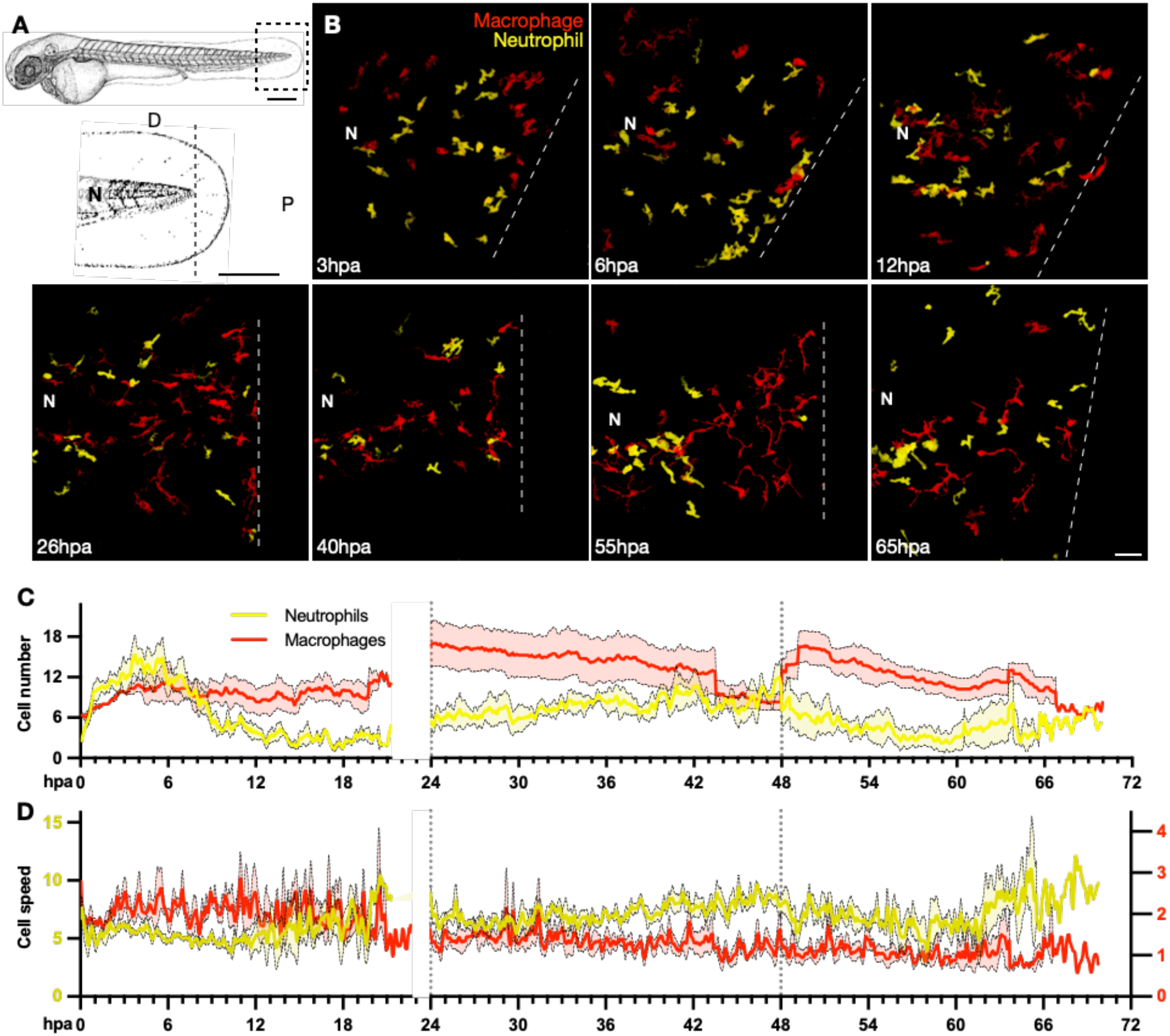
Leukocyte dynamics observed post amputation by 3D+time imaging show three different phases in the regeneration. **(A)** Camera lucida sketches of zebrafish larvae at 2 days post fertilization adapted from Kimmel et al, 1995. (DOI: *<u>10.1002/aja.1002030302</u>)* ^42^. 16x and 34x magnification, dotted line at the level of amputation. Gray dashed line indicates amputation site. N: Notochord, D: Dorsal, P: Posterior. Scale bar 250μm. **(B, C, D)** 2-photon time lapse imaging was made over three overlapping time periods: 0-24 hpa, 24-48 hpa, 48-72 hpa in 3-4 specimens per time period. **(B)** Snapshots of 3D+time imaging of neutrophils (Lys:yellow) and macrophages (MPEG:red) at the site of injury between 3 hpa and 65 hpa indicated bottom left in Tg(LysDsRed); Tg(MPEG:GFP-CAAX) zebrafish larvae. 2-Photon point laser scanning imaging. 3D rendering of the imaged volume (462μm x 462μm x 100μm). Dashed line indicating the amputation site. Scale bar 40μm. **(C)** Number of neutrophils (yellow) and macrophages (red) posterior to the tip of the notochord. Number of cells per time point averaged over 10 minutes. **(D)** Average speed of neutrophils and macrophages overtime (detected as in C). *Cell speed per time point averaged over 10 minutes. Speed indicated in µm/min, yellow scale on the left for neutrophils and red scale on the right for macrophages*.

The onset of microscopical observation was at 15 minutes post amputation (mpa). Neutrophils and macrophages continued to arrive at the site of injury (**Fig. 1B, movie S1, S2**). In unamputated larvae, only few macrophages and even fewer neutrophils were detected in the tail fin **(Fig. S1)**. The overall number of neutrophils and their persistence on site diminished after 6hpa (**Fig. 1C**). Their speed increased from 10hpa onwards as they left the site of injury (**Fig. 1D**), consistent with ending their involvement in regeneration ^39^. A few neutrophils eventually returned to the site of injury between 36 and 48hpa **(movie S3, S4)**.

Macrophages and neutrophils arrived on site with similar speed for the first 4 hours post amputation (**Fig. 1D**). Then macrophages slowed down and stayed on site (**Fig. 1D, movie S3-S6)**. The number of macrophages at the site of injury increased linearly until 24hpa (**Fig. 1C**). This likely reflects an anti-inflammatory state of the tissue, evidenced by macrophage persistence at the site of injury following the absence of neutrophils.

Changes in neutrophil and macrophage dynamics suggest 3 phases of regeneration, which may fit with inflammatory (0 - 6 hpa), anti-inflammatory (6 - 60 hpa) and resolution (60 hpa -72 hpa) phases (**Fig. 1B, movie S1-S6)** ^12,40^. The anti-inflammatory phase, marked by the decrease of neutrophils and persistence on site of macrophages, is the longest phase of regeneration.

The anti-inflammatory phase is marked by the expression of anti-inflammatory signals that modify the cellular environment to initiate tissue reconstruction. Involvement of the TGFβ signaling pathway is part of this process ^41^.

### Macrophages induce the expression of PAI-1 in a specific cell population through TGFβ signaling

Pharmacological inhibition of TGFβ signaling blocks regeneration and alters leukocyte dynamics at the site of injury ^43,44^. Incubation with SB431542, a TGFβ inhibitor, added 30 minutes prior to amputation did not affect the number of neutrophils at the site of injury (**Fig. 2A, 2B)**. On the other hand, the number of macrophages increased from 6hpa onwards **(Fig. S2)**. We infer that the inability to process TGFβ signaling led to an accumulation of macrophages, evidence of sustained inflammation.

**Figure 2:**
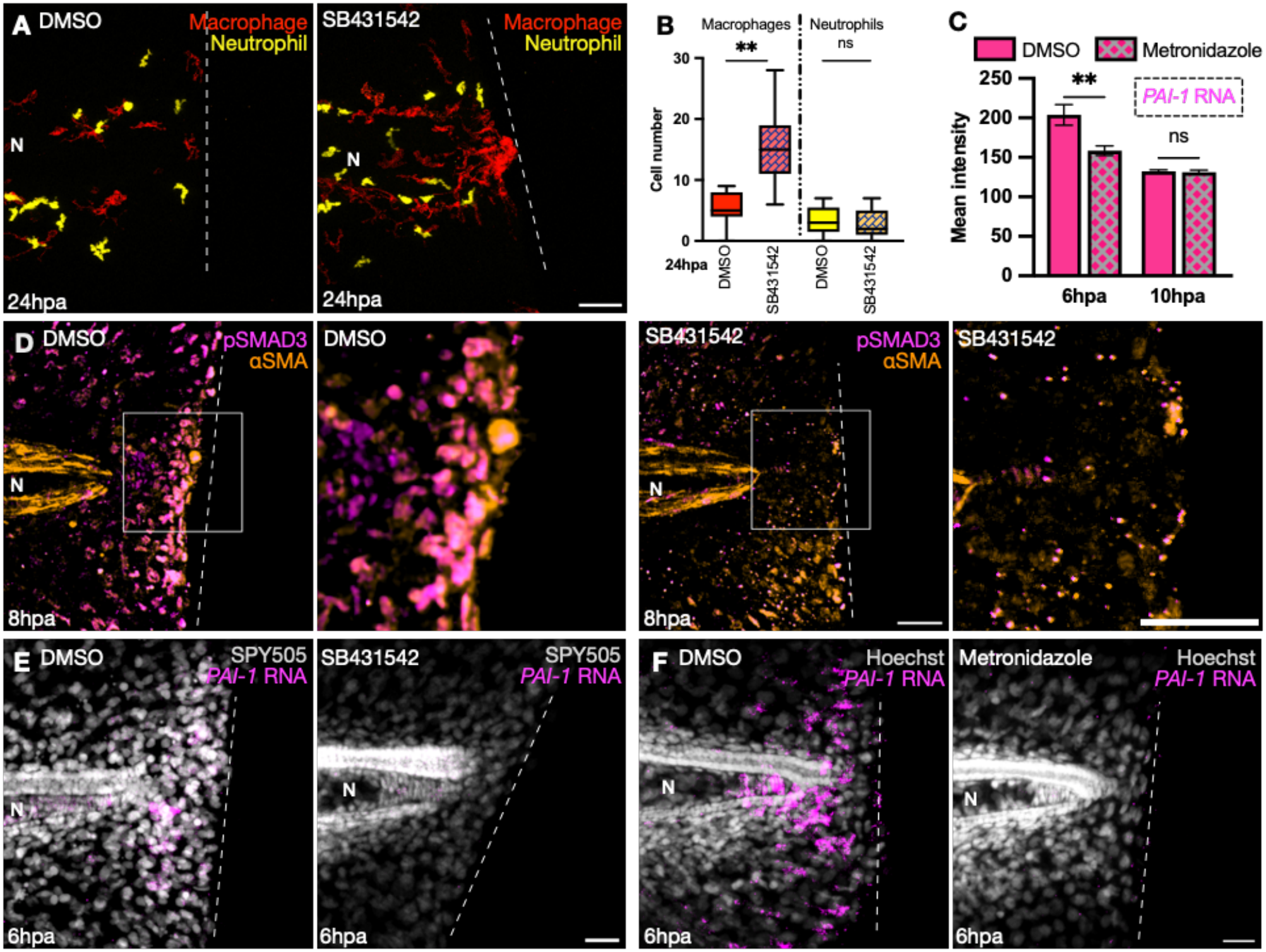
Tissue regeneration is dependent on the secretion of TGFβ by macrophages. **(A)** Macrophages (MPEG; red) and neutrophils (Lys; yellow) at the site of injury at 3dpf 24hpa indicated bottom left in DMSO (control) and SB431542 treated Tg(Lys:DsRed); Tg(MPEG:GFP-CAAX) zebrafish larvae. *Tail fin width maximum projection of 2-photon images. Site of amputation indicated by a dashed line. N: notochord. Scale bar 50μm.* **(B)** Number of macrophages and neutrophils at the site of injury at 3dpf 24hpa (same volume as in B) in Tg(Lys:DsRed); Tg(MPEG:GFP-CAAX) zebrafish larvae treated with DMSO or SB431542. Cell number counted manually in 13 (control) and 15 (treated) larvae from two independent experiments. Median ±min-max. Ordinary one-way ANOVA. ns: not significant, *P < 0.05, **P < 0.05 and ***P < 0.001. **(C)** Mean intensity at site of injury of *PAI-1* RNA HCR at 6 and 10 hpa. *Two independent experiments. Mean ±SEM. 2way ANOVA. ns - not significant,* *P < 0.05, **P < 0.05 and ***P < 0.001. **(D)** pSMAD3 (magenta) and αSMA (orange) stained by IHC at the site of injury in DMSO and SB431542 treated (indicated top left) wild-type zebrafish larvae at 2dpf 8hpa (bottom left). *Site of amputation indicated by a dashed line. N: notochord. Posterior to the right, dorsal up. Tail fin width maximum projection of confocal images. Right panel: magnification of the boxed area. Scale bar 30μm.* **(E)** *PAI-1* RNA (magenta) and nuclei (SPY505 in gray) at the site of injury in DMSO (control) and SB431542 treated (indicated top left) wild-type zebrafish larvae at 2dpf 6hpa (bottom left). *Site of amputation indicated by a dashed line. N: notochord. Posterior to the right, dorsal up. Tail fin width average projection of confocal images. Scale bar 30μm* **(F)** *PAI-1* RNA (magenta) and nuclei (Hoescht in gray) at the site of injury in DMSO (control) and metronidazole treated Tg(MPEG:GAL4, UAS:nfsb-mCherry) zebrafish larvae at 3dpf 6hpa (indicated bottom left of the panel). *Site of amputation indicated by a dashed line. N: notochord. Posterior to the right, dorsal up. Tail fin width average intensity projection of confocal images. Scale bar 20μm*.

At 8hpa we observed increased phosphorylation of SMAD3 and an increase in α-smooth muscle actin (αSMA) by immunohistochemistry (IHC) (**Fig. 2D**). pSMAD3 and αSMA were downregulated upon treatment with SB431542 (**Fig. 2D, S3)**. TGFβ signaling is thus required to activate populations of fibroblasts at the site of injury to rebuild tissue. Activated fibroblasts must be involved in remodeling of the ECM, by synthesis of new ECM components as well as by TGFβ-controlled proteolytic activity.

Consistent with this assumption, PAI-1, inhibitor of the serine protease urokinase plasminogen activator (uPA) is expressed downstream of TGFβ ^45^. *PAI-1* mRNA, not detected in unamputated larvae by hybridization chain reaction (HCR), is present at 6hpa in a small population of cells at the site of injury (**Fig. 2E**). *PAI-1* mRNA was not detected in larvae treated with SB431542. We hypothesized that PAI-1 expression occurs downstream of TGFβ signaling and is dependent on macrophages. This is supported by the absence of *PAI-1 m*RNA upon chemical ablation of macrophages in the zebrafish line Tg(MPEG:GAL4, UAS:nfsb-mCherryF) (**Fig. 2C, 2F, S5**).

Our observations suggest that macrophages recruited at the site of injury secrete TGFβ, which activates a population of fibroblasts characterized by the presence of pSMAD3 and αSMA. Expression of PAI-1 is dependent on the presence of macrophages and TGFβ signaling. The presence of macrophages and the identity of cells they interact with, in particular PAI-1 expressing cells, was further assessed with a transgenic PAI-1 reporter line (see methods).

### PAI-1 is expressed by pSMAD3^+^ αSMA^+^ fibroblasts kept at the tip of the regenerating tail fin by directional movement

The dynamic behavior of PAI-1^+^ cells was explored in the Tg(−4.0PAI-1:H2B-eGFP) reporter zebrafish line, hereafter called PAI-1:GFP. This line expresses nuclear eGFP, driven by a PAI-1 4kb regulatory sequence. Weak staining of the notochord was seen in unamputated larvae. Expression of the reporter appeared in a small cell population at the site of injury at 6hpa and persisted until 72hpa, when regeneration was complete **(movie S7-S12)**. *PAI-1* mRNA was detected by HCR between 3 and 10hpa (**Fig. 3A**). The peak of *PAI-1* RNA expression (at 6hpa) coincides with the behavioral change in leukocytes: reduction in the speed of macrophage migration and a decrease in the number of neutrophils (**Fig. 3B**); consistent with our hypothesis of PAI-1 induction by upon interaction with macrophage-targeted fibroblasts. The spatiotemporal profile of the reporter is consistent with GFP accumulation and half-life in *PAI-*1 mRNA expressing cells (**Fig. 3A, 3B, S6**) ^46^. We cannot formally exclude the possibility of ectopic expression of the PAI-1 reporter triggered by amputation. Our observations validate the relevance of the nuclear Tg(−4.0PAI-1:H2B-eGFP) reporter line to analyze the identity, behavior and role of PAI-1 expressing cells in regeneration.

**Figure 3:**
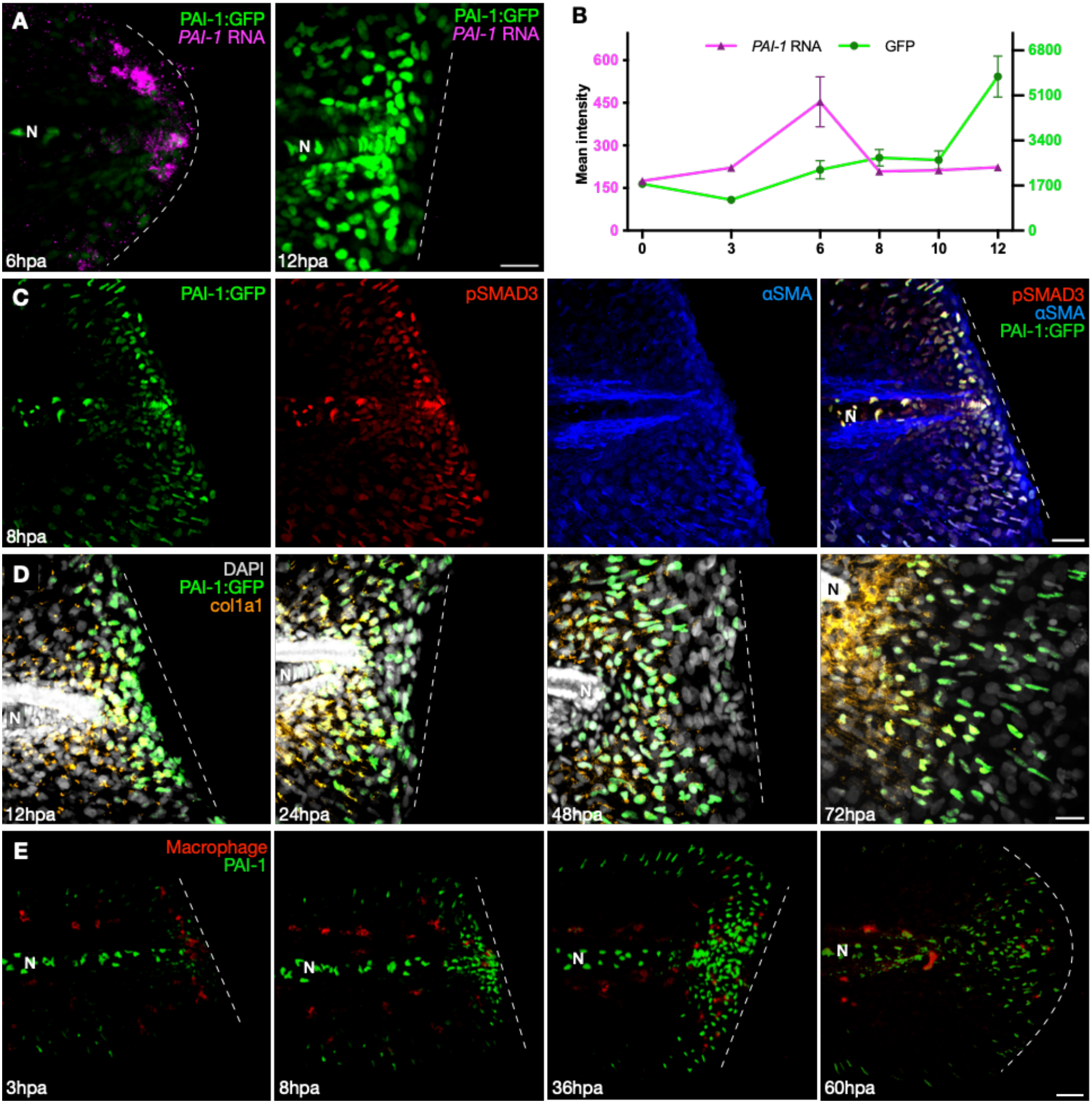
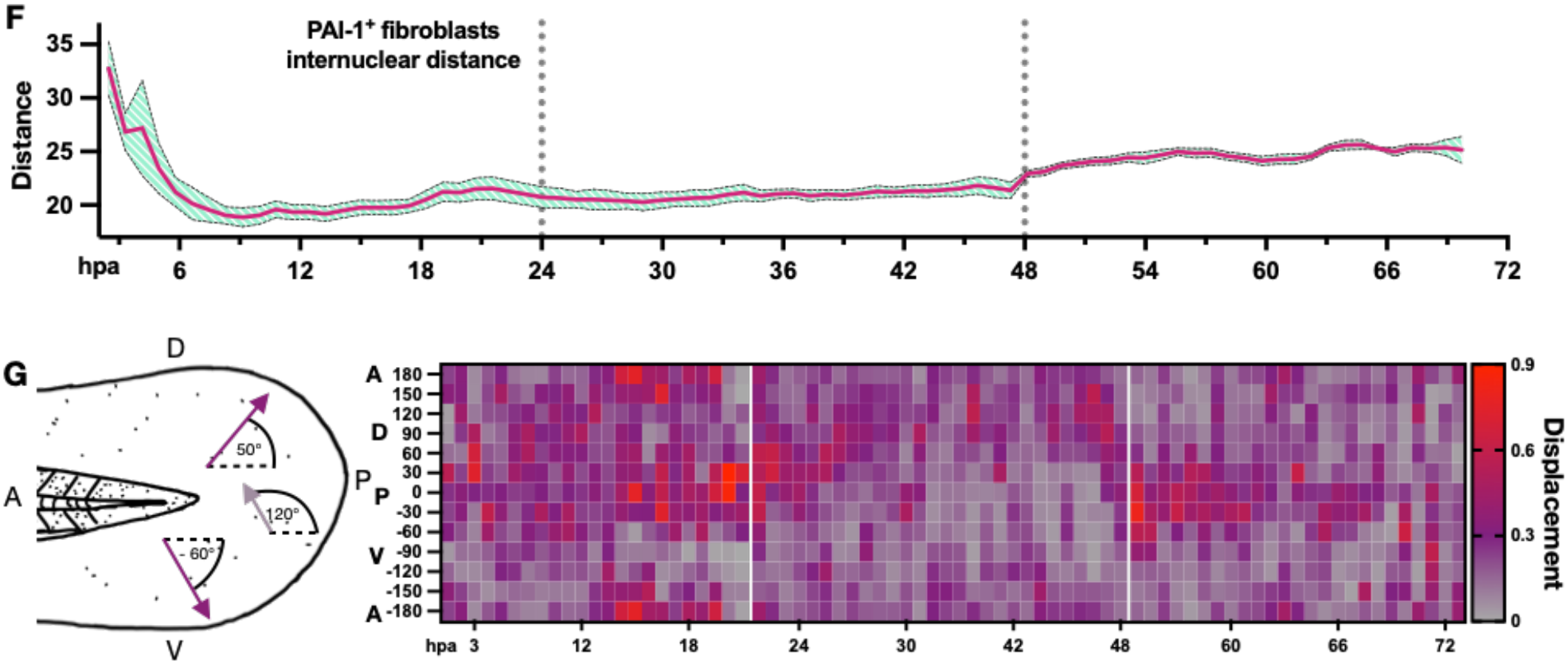
PAI-1 expressing cells are TGFβ-dependent activated fibroblasts with specific cell behaviors and dynamics. **(A)** *PAI-1* RNA (magenta) stained by HCR at the site of injury around PAI-1:GFP (green) cells in PAI-1:H2B-GFP zebrafish larvae at 2dpf 6hpa and 2dpf 12hpa (bottom left). *Site of amputation indicated by a dashed line. N: notochord. Tail fin width average projection of confocal images. Posterior to the right, dorsal up. Scale bar 20μm.* **(B)** Mean intensity of *PAI-1* RNA HCR and PAI-1:GFP at the site of injury between 0 and 12hpa*. Two independent experiments. Mean ± SEM.* **(C)** PAI-1:GFP (green), pSMAD3 (red) and αSMA (blue) stained by IHC at the site of injury in PAI-1:H2B-GFP larvae at 2dpf 8hpa. *Site of amputation indicated by a dashed line. N: notochord. Posterior to the right, dorsal up. Tail fin width maximum projection of confocal images. Scale bar 30μm.* **(D)** Localization of PAI-1:H2B (green) cells in relation to col1a1 (orange) and nuclei (DAPI:gray) stained by IHC in PAI-1:H2B-GFP larvae at 12hpa, 24hpa, 48hpa and 72hpa. *Site of amputation indicated by a dashed line. N: notochord. Posterior to the right, dorsal up. Tail fin width average projection of confocal images. Scale bar 20μm.* **(E, F, G)** 2-photon time-lapse imaging was made through three overlapping time periods: 0 - 24hpa, 24 - 48hpa and 48-72 hpa in 6-8 specimens. **(E)** Snapshots of 3D+Time imaging of PAI-1:H2B-GFP fibroblasts (green) and macrophages (MFAP4:red) at the site of injury between 3hpa and 60hpa indicated bottom left in Tg(PAI-1:H2B-GFP); Tg(MFAP4:mCherryF) zebrafish larvae. 2-photon point laser scanning imaging*. 3D rendering of the image volume. Dashed line indicating amputation site. N: notochord. Posterior to the right, dorsal up. Scale bar 40μm.* **(F)** Average internuclear distance of PAI-1:GFP^+^ fibroblasts at the site of injury overtime. *Distance indicated in μm. Mean ± SEM of 6 - 8 specimens per time step.* **(G)** Displacement orientation relative to the A-P axis from -180° to +180°. *Sum of cells displacement in a given direction over the total number of PAI-1:GFP^+^ fibroblasts, heatmap in μm from 0 in grey to 0.9 in red, mean of 6 to 8 specimens per time step*.

We confirmed by IHC that all PAI-1:GFP^+^ cells in the amputated larva are pSMAD3^+^ and αSMA^+^ (**Fig. 3C, S7, S8**). Treatment of PAI-1:GFP larvae with SB431542 prevented expression of GFP, confirming that expression of PAI-1 requires TGFβ **(Fig. S9)**. This is consistent with the hypothesis that PAI-1:GFP^+^ cells are myofibroblasts activated via TGFβ secreted by macrophages.

In addition to ECM remodeling (**Fig. 3D**), the number of cells need adjustment to rebuild the tissue. We investigated the proliferation of PAI-1:GFP^+^ cells post amputation by 3D+time imaging and cell tracking (**Fig. 3E, movie S8, S10, S12)**. From 8hpa to 72hpa, the number of PAI-1:GFP^+^ cells remained constant, while their proportion relative to the total cell number diminished from 72% to 49% over 64 hours **(Fig. S10-S12)**. The number of unlabeled cells increased from 20 to 150 over 64 hours, a number achievable by 3 successive cell divisions. We hypothesize that the unlabeled cells are responsible for tissue regrowth.

Tissue growth involves a change in cell number and in cell packing **(Fig. S12)**. The average internuclear distance in the blastema increased from 20μm at 0.5hpa to 25μm at 72hpa (**Fig. 3F, S12)**. Such unpacking was not observed in unamputated larvae (internuclear distance constant at 26μm) (**Fig. 3E, S12)**. PAI-1:GFP^+^ cells remained close neighbors throughout regeneration. They remained at the tip of the regenerating tissue owing to active directional movement (**Fig. 3D, 3E, 3G, movie S11-S12)**.

The increased internuclear distance in amputated larvae suggested a deposition of ECM components in extracellular space. This hypothesis was confirmed by the expression and organization of specific ECM components.

### Secretion of ECM components and scaffolding with transient expression of Periostinb

Tissue regeneration involves the remodeling of the extracellular matrix through the secretion of its components and their organization. *Col1a1* and *col12a1b* mRNA were detected in both unamputated and amputated larvae. The amputated larvae showed an increase in expression between 36 and 48hpa (**Fig. 4A, S13, S14**). Increase in collagen mRNA expression was accompanied by an increase in the expression of prolyl 4-hydroxylase β (P4Hβ), required for collagen synthesis ^47^. P4Hβ as stained by IHC was detected in amputated larvae. Its expression at the site of injury increased from 24hpa until 72hpa (fully regenerated tail fin) (**Fig. 4B, 4F)**. P4Hβ was less abundant in unamputated larvae, consistent with the contribution of collagen to the newly formed matrix **(Fig. S15, S16)**.

**Figure 4:**
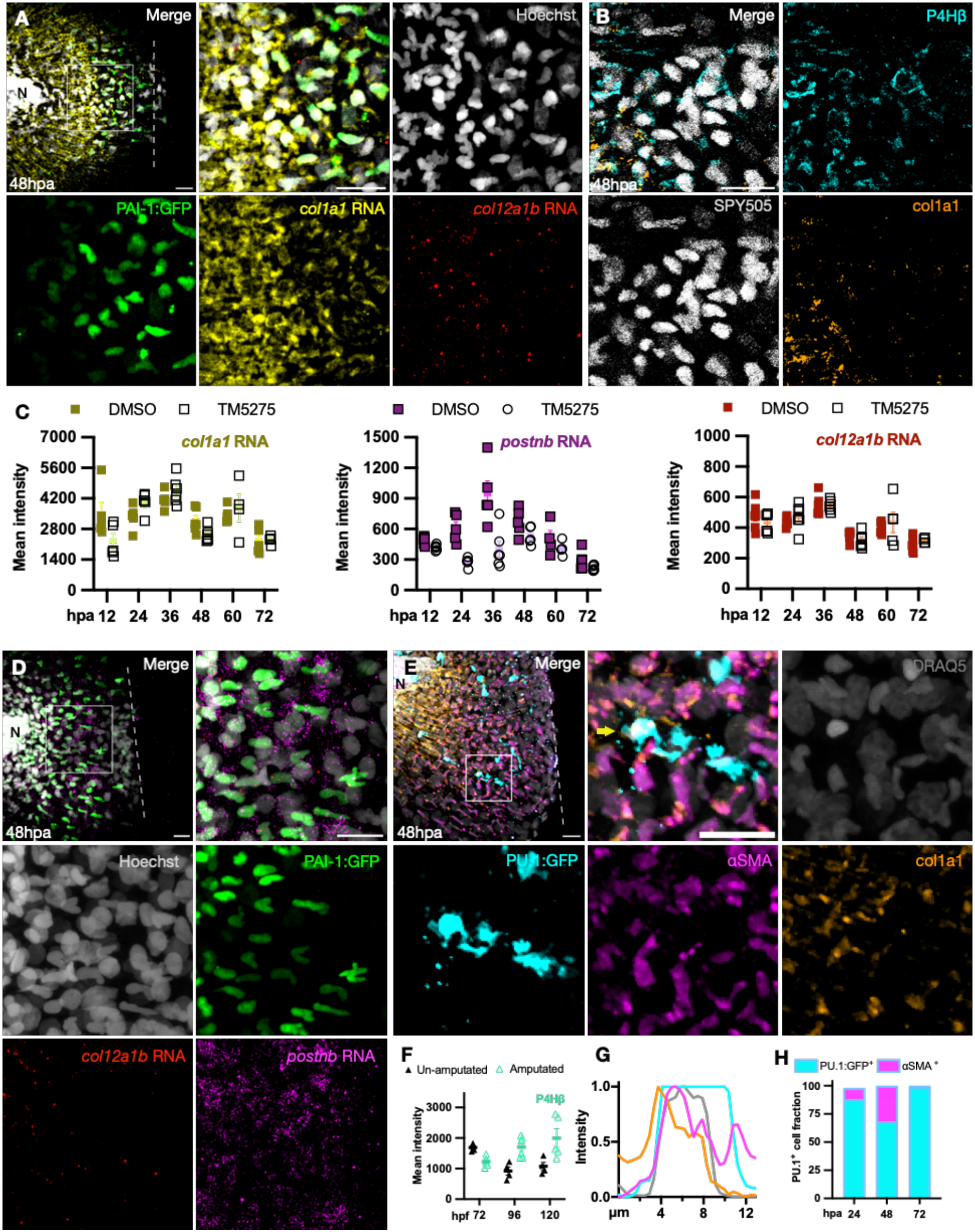
De novo extracellular matrix expression indicates a transiently fibrotic state during tissue regeneration. **(A)** *col1a1* RNA (yellow) and *col12a1b* RNA (red) expression by PAI-1:GFP (green) and resident cells (Hoechst:gray) stained by HCR in PAI-1:H2B-GFP zebrafish larvae at 4dpf 48hpa. *Tail fin width average projection of confocal image. Dashed line indicates amputation site. N: notochord. Left panel shows low magnification. High magnification of boxed area. Posterior to the right, dorsal up. Scale bar 20μm.* **(B)** P4Hβ (cyan) and col1a1 (orange) stained by IHC and ubiquitous nuclear staining (SPY505:gray) in PAI-1:H2B-GFP zebrafish larvae at 4dpf 48hpa. *Tail fin width maximum projection of confocal image. Dashed line indicates amputation site. N: notochord. High magnification. Posterior to the right, dorsal up. Scale bar 20μm.* **(C)** Mean intensities of *col1a1* RNA, *postnb* RNA and *col12a1b* RNA at the site of injury between 12hpa and 72hpa in DMSO and TM5275 treated specimens. *Mean ± SEM. Values from independent specimens plotted. 4-7 specimens per time point.* **(D)** *postnb* RNA (magenta) and *col12a1b* RNA (red) expression by PAI-1:GFP (green) and resident cells (gray) stained by HCR in PAI-1:H2B-GFP zebrafish larvae at 4dpf 48hpa. *Tail fin width average projection of confocal image. Dashed line indicates amputation site. N: notochord. Left panel shows low magnification. High magnification of boxed area. Posterior to the right, dorsal up. Scale bar 20μm.* **(E)** PU.1:GFP^+^ (cyan) and αSMA (magenta) in DRAQ5 (gray) labelled nuclei with col1a1 (orange) stained by IHC in Tg(−9.0spi1b:GFP) zebrafish larvae at 4dpf 48hpa. *Tail fin width maximum projection of confocal images. Dashed line indicates amputation site. N: notochord. Left panel shows low magnification. High magnification of boxed area. Posterior to the right, dorsal up. Scale bar 20μm.* **(F)** Mean intensity of P4Hβ in the tail fin in unamputated and amputated larvae between 72hpf (0hpa) and 120hpf (72hpa) in PAI-1:H2B-GFP zebrafish larvae. *Mean ± SEM. Values from independent specimens. 4-7 specimens per time point.* **(G)** Spatial intensity plot profile of a single cell (arrowhead in Fig. 4E). *Cell contour segmented manually. Raw pixel values normalized to min-max values in each channel.* **(H)** The graph shows the fraction of PU.1:GFP^+^ cells marked by αSMA. *6-9 specimens per timepoints, number of PU.1:GFP*^+^ *αSMA*^+^/ *PU.1:GFP*^+^ *cells*.

Wound healing and tissue growth involve the expression of ECM components like Periostinb. We consistently detected *periostinb* mRNA only in amputated larvae at the site of injury (**Fig. 4D, S17, S18**). *Periostinb* mRNA was detected around PAI-1:GFP^+^ nuclei between 24 and 60hpa, with a peak at 36hpa (**Fig. 4D**). *Periostinb* mRNA synthesis appeared to be dependent on PAI-1 activity (**Fig. 4C, S19)**. Incubation of larvae with the PAI-1 inhibitor TM5275 from 30 minutes prior to amputation onwards reduced *periostinb* mRNA synthesis and impaired tail fin regrowth. TGFβ-activated fibroblasts thus contribute to construction of the ECM through PAI-1-dependent regulation of *periostinb* mRNA synthesis. PAI-1:GFP^+^ *periostinb*^+^ fibroblasts have a transient activity necessary for regeneration.

In zebrafish, de novo ECM synthesis is not expected to lead to ECM overexpression and fibrosis ^48–50^. To confirm this hypothesis we documented the transient de novo expression of ECM during tail fin regeneration. We investigated the presence of PU.1^+^ fibroblasts, using a Tg(−9.0spi1b:GFP) zebrafish line, hereafter called PU.1:GFP ^51,52^. The PU.1 transcription factor is mostly expressed by leukocytes but can also induce the expression of pro-fibrotic/ECM genes in fibroblasts ^52–54^. In amputated larvae we identified two different populations of PU.1:GFP^+^ cells using 3D+Time imaging **(movie S13, S14, S15)**. Besides motile leukocytes, a small population of non-motile PU.1:GFP^+^ cells was present at the site of injury. We confirmed the presence of αSMA^+^ GFP^+^ cells at the site of injury at 48hpa by IHC (**Fig. 4E, 4G, 4H**). These αSMA^+^ GFP^+^ cells were no longer seen at 72hpa. This transient expression is consistent with the fine regulation of larval tail fin regeneration. Beyond the secretion of ECM components, regeneration further requires its proper temporal and structural organization.

### During regeneration the extracellular matrix is reconstructed and rearranged; collagen organization is reliant on fibronectin

We investigated the organization of the ECM and the evolution of its texture by STED microscopy. Fibronectin, col12a1a and col1a1 were immuno-labelled in wild-type (WT) and fn1a^tl43c/tl43c^ (fibronectin mutant) zebrafish larvae ^55^. We distinguished an anterior and a posterior domain of (54.1 µm x 54.1 µm x 7 µm) at the level of the midline at the site of injury **(Fig. S20)**.

In amputated larvae, fibronectin density increased from 24hpa onwards (**Fig. 5A, S21, S23, movie S16, S18)**. Its structure evolved from disjointed punctate to fibrillar structures. In unamputated larvae, fibronectin maintained a punctate pattern with few fibrillar structures. Col1a1 density was similar in amputated and unamputated larvae, constant throughout regeneration **(Fig. S21)**. Col1a1 colocalized with fibronectin in aggregates of punctate at 24hpa, evolving into fibrillar structures at 72hpa **(movie S19, S20)**. We observed col1a1 and fibronectin tubular structures (∼125nm thickness and 1μm inner diameter) in amputated larvae from 48hpa onwards **(movie S17)**.

**Figure 5:**
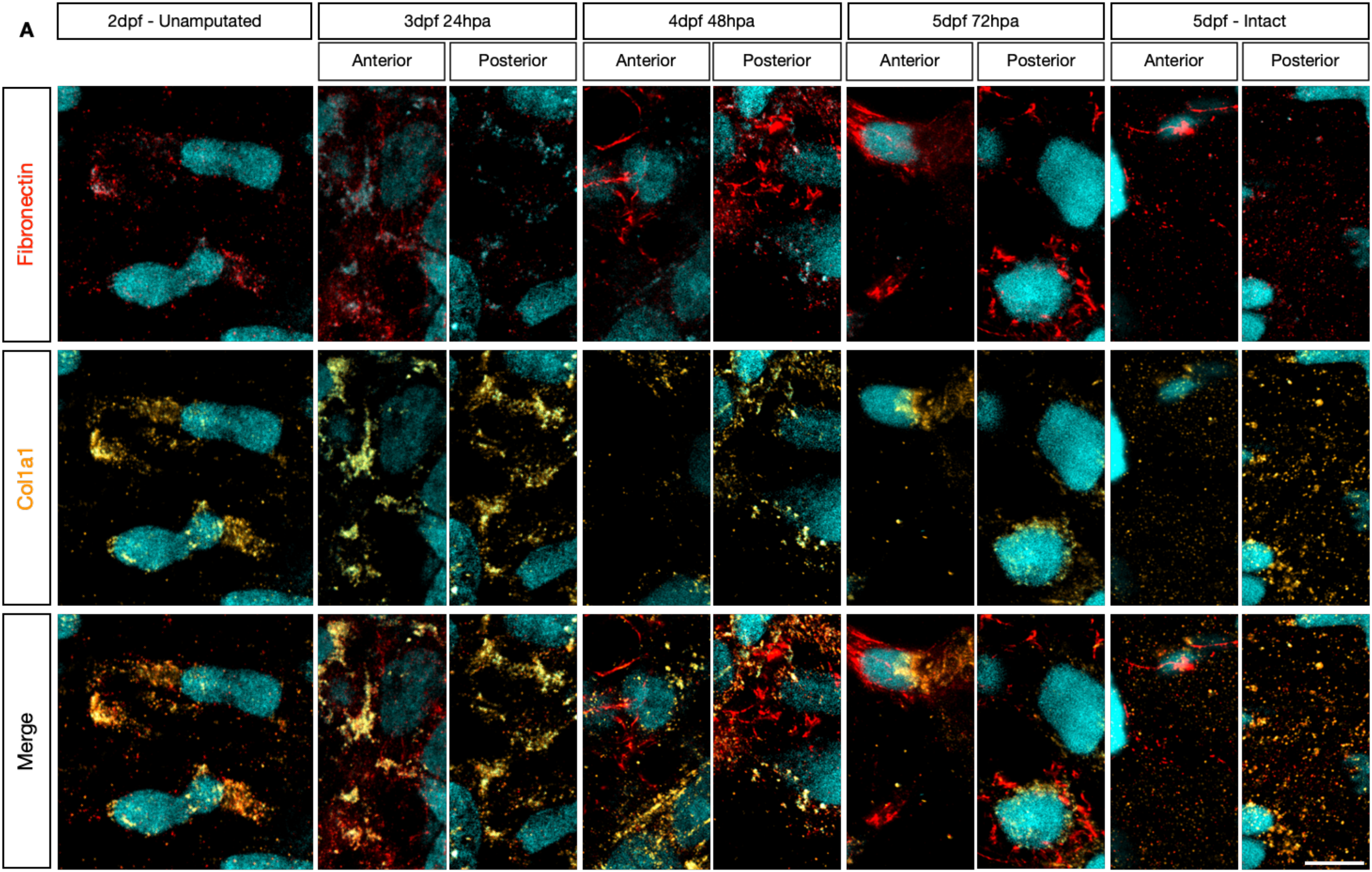
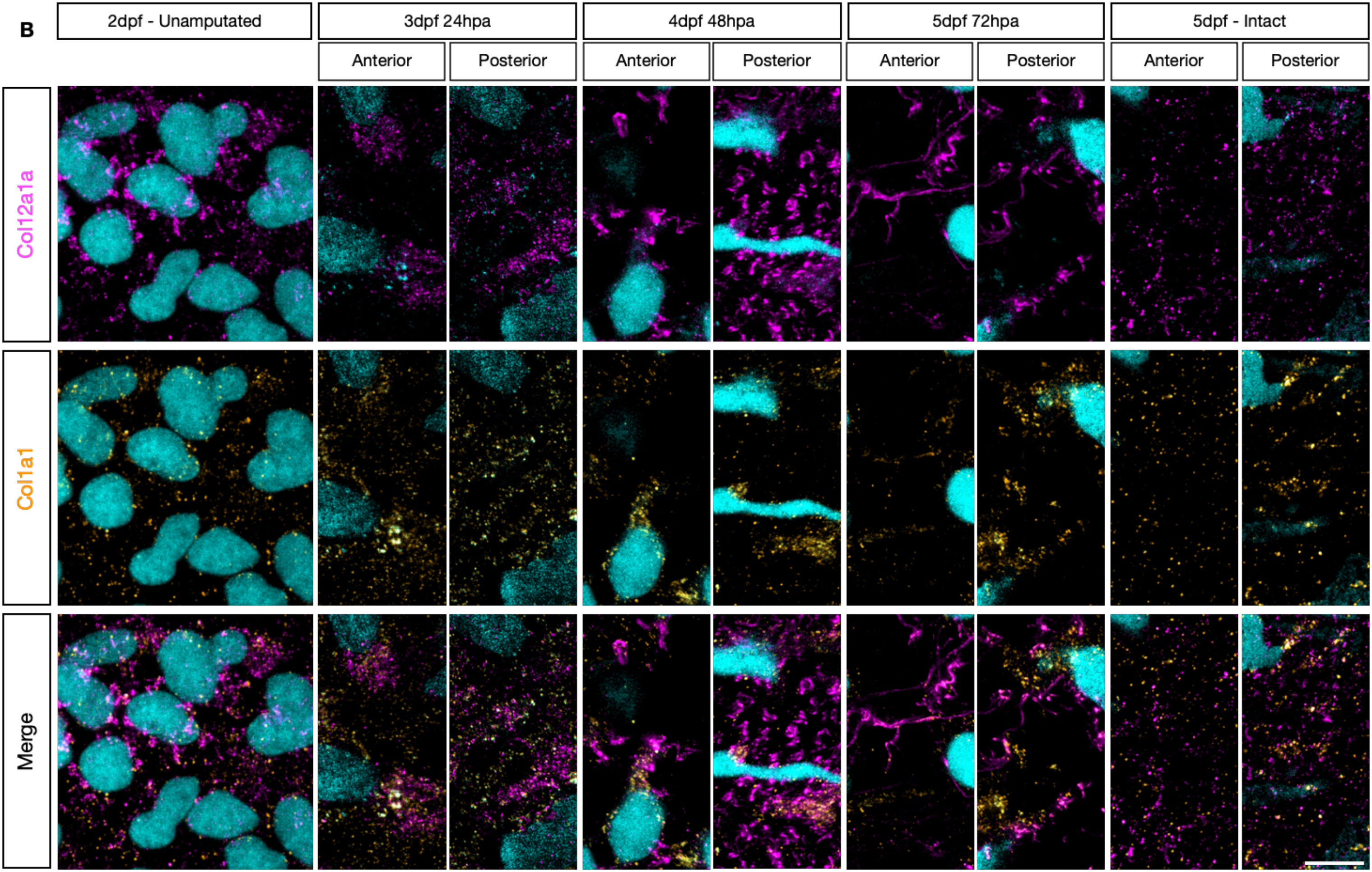
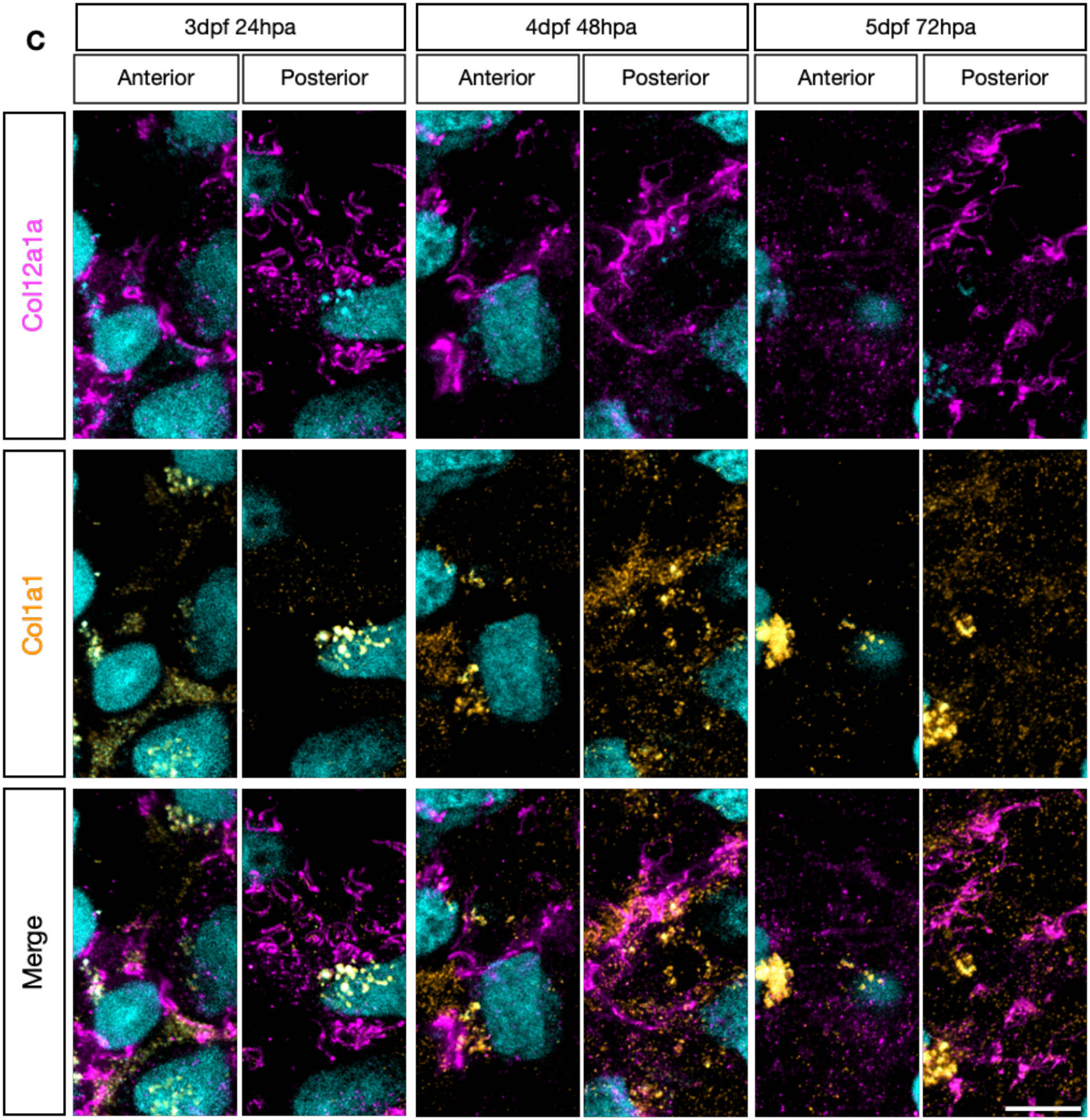
Texture of extracellular matrix pattern evolves during regeneration. Stimulated emission depletion (STED) microscopy of immuno-labelled extracellular matrix components at the site of injury in the caudal tail fin of the zebrafish larvae between 2 and 5 days post fertilization. Imaged volume within the *tail fin is schematized in Fig. S21. Posterior to the right, dorsal up*. **(A)** Fibronectin (red) and Col1a1 (orange) with nuclei (SPY505:cyan) in unamputated (2dpf, 5dpf) and amputated (24hpa, 48hpa, 72hpa) wild-type larvae. Age of larvae indicated in top panel. 3μm maximum projection of STED images. Scale bar 5μm. **(B)** Col12a1a (magenta) and Col1a1 (orange) with nuclei (SPY505:cyan) in unamputated (2dpf, 5dpf) and amputated (24hpa, 48hpa, 72hpa) wild-type larvae. Age of larvae indicated in top panel. 3μm maximum projection of STED images. Scale bar 5μm. **(C)** Col12a1a (magenta) and Col1a1 (orange) with nuclei (SPY505:cyan) in amputated (24hpa, 48hpa, 72hpa) fn1a^tl43c/tl43c^ mutant larvae. Age of larvae indicated in top panel. 3μm maximum projection of STED images. Scale bar 5μm

In unamputated larvae, col12a1a and col1a1 appeared in a punctate pattern throughout the observation period. They did not systematically co-localize and col12a1a puncta were sparse **(Fig. S22, S24)**. In amputated larvae, the pattern of col12a1a drastically changed after 24hpa (**Fig. 5B**). It changed from short curly fibers to elongated fibers, at 48hpa and 72hpa respectively **(movie S21, S23, S24)**. These fibers were more abundant in the posterior of the tail fin **(movie S22)**.

In amputated fn1a^tl43c/tl43c^ (fibronectin mutant) larvae, col12a1a was more dense compared to WT amputated larvae **(Fig. S24)**. The main difference was in the texture of the collagens. Col1a1 distribution retained a punctate pattern. Col12a1a was in disorganized curled fibers from 24hpa onwards. These fibers were not evenly distributed (**Fig. 5C**). These observations point to a requirement for fibronectin to properly assemble collagen fibers during regeneration.

The texture of the ECM in amputated larvae changed during regeneration from punctate to fibrillar structures. The fibrillar matrix correlates with cell movements of PAI-1:GFP^+^ cells, during regeneration. This marks the last phase of the process.

## Discussion

Tissue regeneration relies on the synchronized involvement of multiple components to maintain homeostasis. The power of regeneration confers organismal resilience. Regeneration of the zebrafish larval tail fin provides a unique experimental model to observe the entire process *in toto* and *in vivo*. Our investigation identifies five temporal windows, each with distinct cellular dynamics and molecular activities: 1. Recruitment of leukocytes; 2. Activation by TGFβ of a sub-population of PAI-1^+^ fibroblasts; 3. Proliferation of PAI-1^-^ cells; 4. Remodeling of the ECM with *periostinb* expression and overall change in ECM texture from punctate to fibrillar, and 5. Completion of regeneration by 3dpa.

### Changes in leukocyte dynamics indicates changes in their function

The differential recruitment of macrophages and neutrophils together with a behavioral change in macrophages from an inflammatory to a fibrotic state has been previously characterized ^12,56^. Our data supports this phenotypic switch in much greater detail in terms of cell behaviors, cellular interactions and cell signaling.

Our analysis of leukocyte dynamics provides a 2.5 minute temporal resolution over the entire 72 hour observation window. Their behavioral changes include persistence at the site of injury and a change in cell number. Cell tracking provided evidence of neutrophils briefly returning between 20 to 40hpa. Chemoattraction might have become too weak thereafter to keep them on site.

The change in macrophage behavior is hypothesized to be due to communication between resident fibroblasts and macrophages. Macrophages slow down with longer persistence at the site of injury from 24hpa onwards. This is consistent with their interaction with fibroblasts to promote tissue regrowth. The number of macrophages and neutrophils and their behavior at the site of injury is similar in amputated and unamputated larvae at 72hpa, consistent with complete regeneration.

### TGFβ induces the differentiation of blastemal cells into fibroblasts and initiates tissue regrowth

The change of leukocyte behavior at 6hpa, the decrease in neutrophil number and speed of macrophage migration all coincide with the secretion of TGFβ, an anti-inflammatory mediator necessary for tissue regeneration. Unexpectedly, inhibition of TGFβ signaling increased the recruitment of macrophages, presumably by preventing the switch from their pro-inflammatory to an anti-inflammatory state. Inhibition of TGFβ signaling leads to a chronic inflammatory response in human mucosal tissue ^57^. Secretion of TGFβ by macrophages at 6-8hpa activates pSMAD3^+^ αSMA^+^ PAI-1:GFP^+^ in a specific population of fibroblasts. While *PAI-1* mRNA expression was transient, more than 70% of the cells at the site of injury were PAI-1:GFP^+^. We propose that PAI-1 expressing cells are blastemal cells that differentiate into fibroblasts that secrete Periostinb, an ECM component that marks the onset of scaffold construction during wound healing.

The hypothesis that PAI:GFP^+^ cells are fibroblasts that underwent TGFβ**-**triggered differentiation fits the observation of their limited proliferation. We hypothesize that the proliferation required for tissue regrowth involves PAI-1 reporter negative cells. This is consistent with our cell count, which is explained by ∼ 3 rounds of cell division of PAI:GFP^-^ cells. These cells might have maintained the characteristics of blastemal cells.

### Behavioral changes of fibroblasts coincides with de novo expression of ECM components

The extracellular matrix acts as a dynamic regulatory scaffold. The texture of the ECM also impacts the bioavailability of signaling molecules post amputation ^58^. ECM organization and composition of the ECM affects cell behaviors, like migration ^59^. ECM provides structural support for cells to attach and migrate. Increased ECM deposition at 36hpa is inferred from the expression of *col1a1* mRNA and *col12a1b* mRNA. We hypothesize that rearrangement of the ECM occurs after its deposition. The newly generated matrix modifies cell packing, permits cell migration and accounts for an increase in tail fin length.

We saw *de novo* expression of *periostinb* RNA, an ECM component required for wound healing, tissue growth and ECM construction ^60,61^. Sustained expression of Periostinb is a marker of fibrosis ^62^. In cardiac regeneration in zebrafish, a transiently fibrotic state is characterized by the overexpression of ECM components, including periostinb ^26^. We observe a similar temporal pattern of ECM expression. PAI-1:GFP^+^ fibroblasts activated by TGFβ start moving directionally at the time of Periostinb expression. This suggests a requirement for the newly built ECM scaffold to guide cell movements.

TGFβ signaling undergoes a positive feedback loop ^63,64^. In any case, the architecture of the gene regulatory networks responsible deserve exploration in further detail. It might involve additional components of the TGFβ superfamily and their receptors that are targeted by SB431542 ^65^.

The observation that PU.1 is expressed in αSMA^+^ cells supports the notion of a transient fibrotic state. PU.1^+^ fibroblasts have been identified in tissue fibrosis ^52^. PU.1^+^ fibroblasts occur in cases of systemic sclerosis, idiopathic pulmonary fibrosis, autoimmune hepatitis and rheumatoid arthritis.

Expression of *Periostinb* mRNA and PU.1:GFP reporter marked two different populations of fibroblasts. The majority of cells in our model is PAI-1:GFP^+^ *periostinb*^+^. The proportion of PU.1^+^ fibroblasts in zebrafish is much smaller than identified in the mammalian system. In both settings, however, the markers point to the heterogeneity and plasticity of fibroblasts.

### Evolution of the texture of the extracellular matrix

Exogenous provision of extracellular matrix components improves tissue regeneration ^66,67^. Injection of decellularized zebrafish cardiac ECM into mouse myocardium after infarction improves its regeneration ^38^. The composition of the regenerating ECM is different from that of normal ECM, but the actual structural differences are not known. Our study showed an evolution of ECM texture in the course of regeneration. In unamputated larvae, ECM components showed a punctate pattern with very few fibers at 5dpf. In amputated larvae, the structure of fibronectin, col1a1 and col12a1a is rearranged from a punctate to a fibrillar architecture. This suggests that the newly formed scaffold favors cell displacement ^68,69^. Both cells and signaling molecules interact with the ECM. TGFβ binds to the fibronectin ED-A domain and integrins bind to the RGD sequence of collagen 12 ^70–72^. We suggest that short fibrillary ECM reduces the bioavailability of factors released into extracellular space. As fibers elongate, bioavailability might be reduced even further. This scenario fits with dampened chemoattraction and signaling activity that mark the end of regeneration. By 5dpf 3dpa, the only difference observed between amputated and unamputated larvae is ECM structure. The fibrillar texture could correspond to a more mature state of the ECM than the punctate pattern seen in the developing unamputated larvae and kept unchanged during the observation period.

## Conclusion

The ability to repair traumatic injuries is an advantageous trait. After amputation zebrafish larvae can regenerate their tail fin in 3 days. We correlate the dynamics of leukocytes with their role during tissue regeneration. We identify a population of fibroblasts, activated by TGFβ secreted by macrophages that are pSMAD3^+^ αSMA^+^ and PAI-1^+^. TGFβ-activated fibroblasts show a specific gene expression profile and a particular behavior: they express *PAI-1* mRNA prior to expression of the ECM component *periostinb*. The inhibition of PAI-1 activity is correlated with a decrease in *periostinb* mRNA, the mechanistic details of which remain to be explored. At a late stage of regeneration, PAI-1:GFP^+^ fibroblasts migrate towards the tip of the tail fin. Alterations in ECM secretion and remodeling correlate with changes in cell behavior and function during regeneration. At the same time, the extracellular matrix evolves from a punctate to a fibrillar architecture. This change is hypothesized to favor cell migration and downregulate signaling molecules, such as TGFβ, thereby preventing chronic fibrosis. ECM texture should be considered as a possible diagnostic and prognostic marker in clinical studies. Treatments based on the transfer of stem cells and ECM from non-human primates or humans have enhanced regenerative potential in human (ClinicalTrials.gov NCT04396899, NCT01772810, NCT0300541, NCT06335394) ^73,74^. Zebrafish larvae provide a model for a multiscale approach of molecular and cellular dynamics during regeneration. The development of stem cell and ECM-based therapies may benefit from the insights gained in the zebrafish model.

## STAR Methods

### Key resources table

| **REAGENT or RESOURCE** | **SOURCE** | **IDENTIFIER** |
|---|---|---|
| **Experimental models: Zebrafish** |  |  |
| WT - TL | École normale supérieure, Paris | N/A |
| Tg(L5C6:H2B-eGFP) | See Methods | N/A |
| Tg(EF1α:H2B-mCherry) | Bioemergences<sup>75</sup> | ZDB-FISH-150901-2743 |
| Tg(LysDsRed2) | Crosier Lab, LPHI | ZDB-ALT-071109-3 |
| Tg(MPEG:GFP-caax) | Renshaw Lab, LPHI | ZDB-ALT-160217-7 |
| Tg(MPEG:GAL4; UAS:nfsb-mCherryF) | Levraud Lab, Lieschke Lab<sup>76</sup> | ZDB-FISH-150901-24959 |
| Tg(-4.0PAI-1:H2B-GFP) | See Methods | N/A |
| Tg(mfap4:mCherryF) | LPHI | ZDB-ALT-190115-2 |
| (-9.0spi1b:GFP) | European Zebrafish Resource Center, <sup>51</sup> | ZDB-FISH-150901-25153 |
| fn1a<sup>tl43c/tl43c</sup> | European Zebrafish Resource Center, <sup>55</sup> | ZDB-FISH-150901-25153 |
| **Pharmaceutical drugs** |  |  |
| SB431542 | MCE | HY-10431 |
| Metronidazole | Sigma-Aldrich | M3761 |
| TM5275 | MCE | HY-100447 |
| MS-222 (Tricaine) | Sigma-Aldrich | A5040 |
| 1-Phenyl-2-thiourea (PTU) | Sigma-Aldrich | P7629 |
| **Antibodies** |  |  |
| Anti-pSMAD3-Alexa488 (1:100) | AbCam | ab310954 |
| Anti-spi1b (1:200) | GeneTex | GTX128266 |
| Anti-αSMA (1:200) | GeneTex | GTX124505 |
| Anti-P4Hβ (1:300) | Cell Signalling Technology | 3501T |
| Anti-col1a1 (1:500) | Developmental Studies Hybridoma Bank | SP1.D8-c |
| Anti-col12a1a (1:500) | Boster Bio | DZ41260 |
| Anti-fibronectin (1:200) | Sigma-Aldrich | F3648 |
| Anti-GFP (chicken primary, 1:500) | Aves Labs | GFP-1010 |
| Anti-GFP (mouse primary, 1:500) | ThermoFisher | A11120 |
| Goat Anti-Rabbit IgG H&L - Dylight488 (1:500) | AbCam | ab96883 |
| Goat anti-Mouse IgG1 - Alexa 568 (1:500) | ThermoFisher | A21124 |
| Goat anti-Mouse IgG - Alexa 633 (1:500) | ThermoFisher | A21052 |
| Goat anti-Rabbit IgG - Alexa 568 (1:500) | ThermoFisher | A11036 |
| Goat anti-Chicken IgY - Alexa 488 (1:500) | ThermoFisher | A11039 |
| Goat anti-Rabbit IgG - Alexa 405 (1:500) | ThermoFisher | A31556 |
| Goat Anti-Mouse IgG H&L - Alexa 594 (1:500) | ThermoFisher | A11032 |
| Goat Anti-Rabbit IgG - STAR635P (1:500) | Abberior | ST635P-1002 |
| **Dyes** |  |  |
| DRAQ5 (1:1000) | ThermoFisher | 62254 |
| Hoechst 33258 (1:500) | Molecular Probes | H-3569 |
| DAPI (1:1000) | Invitrogen | D3571 |
| SPY505 (1:1000) | SProYchrome | SC101 |
| **DNA Probes (HCR)** |  |  |
| serpine1-B5 | Molecular instruments, Inc. | N/A |
| postnb-B3 | Molecular instruments, Inc. | N/A |
| col12a1b-B5 | Molecular instruments, Inc. | N/A |
| col1a1-B3 | Molecular instruments, Inc. | N/A |
| B3-546 | Molecular instruments, Inc. | N/A |
| B5-647 | Molecular instruments, Inc. | N/A |
| **Software** |  |  |
| FIJI (ImageJ) | Schindelin J, et al., <sup>77</sup> | N/A |
| Mov-It | Bioemergences<sup>78</sup> | N/A |
| GraphPad Prism 10.4.2 | GraphPad | N/A |
| **Others** |  |  |
| I<sub>2</sub>BNH2BGFP-PCRPAI4kB | See Methods | N/A |
| HCR™ RNA-FISH (v3.0) | Molecular instruments, Inc. | https://www.molecularinstruments.com/ |
| DMSO | Sigma-Aldrich | D8418 |

### Experimental model and study participant details

#### Zebrafish husbandry and maintenance

Adult zebrafish (*Danio rerio*) strains were kept at 27.5 °C, under a 10/14 hour light cycle. Embryos were collected from mating adult zebrafish and selected for fluorescence using a fluorescent dissecting scope.

Experiments were performed in Tüpfel long fin (TL) zebrafish strain as wild-type, Tg(L5C6:H2B-eGFP) and Tg(EF1α:H2B-mCherry) to visualize cell nuclei, Tg(LysDsRed) and Tg(MPEG:GFP-CAAX) to visualize neutrophils and macrophages, respectively, Tg(MPEG:GAL4, UAS:nfsb-mCherryF) to conditionally ablate macrophages, Tg(−4.0PAI-1:H2B-GFP) to visualize the nuclei of PAI-1 expressing cells, Tg(mfap4:mCherryF) to visualize macrophages, Tg(−9.0spi1b:GFP) to visualize PU.1 expressing cells and fn1a*^tl^*^43c^*^/tl^*^43c^ fn1a loss of function.

### Methods details

#### Zebrafish regeneration model

Zebrafish embryos were bleached at 8hpf and grown at 27.5 °C in embryo medium (EM) with methylene blue. At 10hpf, 0.003% PTU (1-Phenyl-2-thiourea) was added to the EM to reduce pigment formation. Embryo were dechorionated at 24hpf. At 48hpf, larvae were placed on an agar bed, with 1.28 μM Tricaine (MS-222) as an anesthetic. The caudal tail fin was cut with a scalpel posterior to the notochord. Amputated larvae were transferred to fresh EM with PTU (without tricaine) until imaging.

#### Generation of transgenic line

*PAI-1* regulatory sequence on chromosome 7 was isolated from the BUSM1 library ^79^. The -4.0kB regulatory sequence upstream of PAI-1 initiation of translation was synthesized by PCR and was subcloned into an I-SceI backbone vector to drive the expression of the H2B:eGFP reporter ^80^.

The construct was injected at the one cell stage in GAB (Golden-AB zebrafish) embryos (2nL at 50μg/mL with I-SceI enzyme (New England Biolabs) in CutSmart buffer and phenol red. Embryos were grown at 29.0 °C for 1 day. At 48hpf, larvae were screened for GFP expression. Selected larvae were grown to adulthood. Potential founders were screened by out-crossing with WT.

The promoter of the zebrafish gene encoding the large subunit of the ribosomal protein 5 on chromosome 6 (zrpl5c6) was cloned to drive the expression of the nucleus-targeted protein (H2B:eGFP). Primers zRPL5C6P1 (5’ GTCACTCACCACAGTTGCTT 3’) and zRPL5C6E2N (5’ TTATAGCGGCCGCTCACTACTTTAACGAATCCCT 3’) were used to amplify a 5.7kB fragment upstream of the first exon of the zrpl5c6 gene. The PCR fragment was ligated to the coding phase of the nucleus-targeted H2B:eGFP protein. The L5C6 transgenic construct was based on the Tol2 transgenesis system. The transgenic line was generated as described by Suster ML, et al. ^81^.

### Drug treatment

Zebrafish larvae were treated with SB431542 or TM5275, to inhibit TGFβ or PAI-1 activity, respectively. SB431542 (100mM) and TM5275 (30mM) were kept frozen in DMSO. SB431542 was used at 100μM concentration and TM5275 was used at 30μM concentration. Zebrafish larvae were incubated 30 minutes prior amputation with the drugs (with PTU). The drug added medium was renewed at 84hpf to ensure optimal inhibition. Controls were incubated in EM, 0.1% DMSO.

Tg(MPEG:GAL4, UAS:nfsb-mCherryF) zebrafish larvae were treated with metronidazole to induce nitroreductase activity and macrophage depletion ^76^. Zebrafish larvae were screened for mCherry staining at 2dpf and incubated in EM, 10mM metronidazole. At 3dpf, larvae were screened for mCherry and mCherry negative larvae were selected, amputated and fixed at different time points.

### Whole mount immuno-histochemistry

Zebrafish larvae were fixed in 4% PFA PBS 1X for 30 minutes at room temperature. The specimens were washed with PBS-Tween 0.5% (PBT) three times for 5 minutes each. The specimens were dehydrated with successive Methanol:PBT washes from 0%, 25%, 50%, 75%, 100% for 5 minutes and replaced kept in fresh 100% Methanol. Specimens were stored at -20 °C for at least 2 days. Specimens were rehydrated with Methanol:PBT washes 75%, 50%, 25% and 0% for 5 minutes each. The specimens were permeabilized in (PS) 5% BSA, 1.5% Triton X-100, 0.04% sodium azide in PBS 1X at 27.5 °C overnight. PS was replaced with PS containing primary antibody and incubated at 27.5 °C for two days. PS was replaced with PS containing secondary antibodies and dyes and incubated at 27.5 °C overnight. The specimens were washed in PBT twice for 30 minutes and mounted for confocal laser scanning microscopy in PBS 1X.

Primary and secondary antibodies and their dilutions are detailed in the resources table.

### Whole mount multiplex fluorescent In Situ Hybridization (hybridization chain reaction (HCR))

Zebrafish larvae were fixed in 4% PFA PBS 1X for 30 minutes. The specimens were washed with PBS-Tween 0.5% (PBT) three times for 5 minutes. They were dehydrated through a serial methanol/PBST dilution from 0% to 100% and stored at -20 °C for at least 2 days. The specimens were rehydrated in a serial methanol/PBST dilution from 100% to 0%.

Specimens were incubated in probe hybridization buffer (Molecular Instruments, Inc.) for 30 minutes at 37 °C. This was replaced with probe hybridization buffer containing probes at 1 pmol. Specimens were incubated at 37 °C overnight, and washed with probe wash buffer (Molecular Instruments, Inc) 4 times for 15 minutes each at 37 °C and SSCT (1x SSC Buffer + 0.1% Tween 20) twice for 5 minutes. Specimens were placed in amplification buffer (Molecular instruments, Inc.) for 30 minutes at room temperature. 30 pmol of h1 and h2 hairpins were prepared separately and heated at 95 °C for 90 seconds and cooled in the dark for 30 minutes. The amplification buffer was replaced with amplification buffer containing hairpins. Specimens were incubated overnight at room temperature then washed in 5x SSCT twice for 5 minutes, twice for 30 minutes and once for 5 minutes before mounting for confocal laser scanning microscopy.

### 2-photon point laser scanning and confocal laser scanning microscopy imaging

3D+time live imaging of specimens were performed using an upright Leica SP5 or Leica SP8 2-photon point laser scanning microscope. Mounting was done in a 30mm Petri dish with agarose wells made with a 3D printed mold. Specimens were placed in the wells and mounted using 0.5% low-melting agarose. The Petri dish was filled with EM with 1.28 μM tricaine and 0.003% w/v PTU. The amputation site was imaged either as a 3D snapshot or as a 3D+time sequence. Typically, images were 512px x 512px, with 1 μm z-steps taken with a 20x/1 NA or 25x/1.1NA water dipping objective using 980nm and 1030/1040nm 2-photon excitation. Leukocyte dynamics were imaged every 2.5 minutes, while fibroblast dynamics and PU.1^+^ cell dynamics were imaged every 5 minutes.

Fixed specimens were imaged with an upright Zeiss LSM 780 laser scanning confocal microscope. Specimens were mounted on a coverslip covered by an agar bed. The amputation site was imaged as a 3D snapshot. Typically, the image was 1024×1024, with 1-1.5 μm steps taken with a 20x/1.0 NA or 40x/1.0 NA water dipping objective.

### Stimulated emission depletion (STED) microscopy

STED microscopy was performed with an inverted Leica Stellaris 8 STED FALCON microscope. The amputation site of immuno-labelled specimens were imaged with a 86x/1.2 NA water objective with 2D or 3D STED. Typically, the image was 1720px x1720px (54.1 μm^2^), with a 1 μm (2D STED) or 0.1 μm (3D STED) z-step. 660nm and 775nm STED depletion lasers were used. Images consisted of four channels, two confocal channels and two STED channels. Secondary antibodies tagged with Alexa fluor 598 and STAR635P were used to label STED targeted components.

### Visualization of 3D+time data

3D+time raw datasets were converted to .vtk files and visualized with Mov-IT software ^78^. Images of labelled nuclei were filtered using CSBdeep software ^82^.

#### Quantification and statistical analysis

##### Cell detection and measurement of the internuclear distance

Labelled nuclei were detected with the custom-made Mov-IT detection tool. Nuclei detection was validated manually. Average internuclear distance was estimated with the custom designed tool available through the Mov-It interface. Neighboring cells were found with a Voronoi approximation.

##### Pre-processing and cell tracking

3D+time images of nuclei labelled zebrafish were registered to compensate for specimen movement (drift) at the tip of the notochord taken as a reference. For other type of images the tail end of the zebrafish was used as a landmark for registration.

Nuclei labelled cells were tracked with the Mov-It software tool. Cell tracking was validated manually using the Mov-It interface. Only validated tracks were used for analysis.

Cytoplasm or membrane labelled cells were tracked manually using Mov-IT interactive visualization interface.

##### Directionality of trajectories

The orientation of cell displacement was calculated as the sum of cell displacement within sectors of 30° between the anterior/posterior axis. We normalized displacement by the number of cell in time. The schematics of the method are in Fig 3G.

##### Visualization of HCR and IHC data and measurements of intensity

Images were visualized on FIJI ^77^. A 3×3 pixel median filter was applied to confocal images. Maximum intensity projections were used for visualization. Average intensity projections were used when ubiquitous nuclear staining was present.

Measurements of intensity were performed on raw z-stacks. A Region of Interest (ROI) was manually drawn over the site of injury (posterior to the tip of the notochord). Mean intensity was measured on a sum stack projection. Mean intensity values were plotted.

HCR and IHC experiments used for quantification of mean intensities were performed simultaneously to avoid variations in fluorescence. Imaging was done in the same session with the same microscopy parameters, i.e, image size, z-step interval, detectors’ wavelength range, laser power.

##### Visualization and analysis of STED images

Images acquired by STED microscopy were visualized on FIJI ^77^. A 3×3 pixel median filter was applied. The two STED channels were separated from the confocal channels. The default threshold was set for independent channels using Fiji and converted to binary to calculate ECM density. Pearson’s correlation coefficient (colocalization coefficient) of the two STED channels were calculated with the BIOP JACOP plugin on FIJI ^83^.

##### Statistical Analysis

Results were visualized and analyzed with GraphPad Prism 10.4.2 software. We performed a 2way ANOVA for multiple comparisons. For independent tests, an ordinary one-way ANOVA was used. P values were adjusted using a Šídák’s multiple comparisons’ test. Significance levels are indicated as ns - not significant, *P < 0.05, **P < 0.05 and ***P < 0.001.

## Resource availability

### Materials availability

Movies, raw datasets, and cell tracking data are available on the BioEmergences website: http://bioemergences.eu/regeneration/ login: Regen Password: ImBatman3:3

Digital tracks used for cell dynamic analysis can be downloaded from the BioEmergences database and displayed on Mov-It software tool.

## Acknowledgements

We thank Hidde Ploegh for critically reading the manuscript. We acknowledge the EMBL, Heidelberg imaging centre and Dietrich Walsh who assisted with STED microscopy. We thank Jean-Pierre Levraud and Graham Lieschke for the MPEG:GAL4;UAS:nfsb-mCherry zebrafish line. We thank Vikas Trivedi and lab for assistance with HCR. -9.0spi1b:EGFP and fn1a^tl43c^ zebrafish line were provided by A. Thomas Look (Dana-Farber Cancer Institute, Boston) and Exelixis, Inc., San Francisco, respectively and obtained from the European Zebrafish Resource Center of the Karlsruhe Institute of Technology (KIT). We like to thank Furthmayr, H. (Yale University) for SP1.D8 antibody obtained from Developmental Studies Hybridoma Bank, Iowa. SP and this work were supported by INFLANET, European Horizon 2020 Marie Skłodowska-Curie Actions Grant No. 955576. SP is a student from the FIRE PhD program funded by the Bettencourt Schueller foundation and the EURIP graduate program (ANR-17-EURE-0012). SP is the recipient of EMBL Christian Boulin Fellowship to perform STED microscopy. This work was supported by France BioImaging infrastructure ANR-10-INBS-04, ANR-11-EQPX-029 and University Paris Cité grants to NP.

## Contributions

Conceptualization, S.P., N.P.; Data curation, S.P.; Formal analysis, S.P.; Funding acquisition, N.P.; Investigation, S.P.; Methodology, S.P., N.P.; Transgenic plasmid generation, I.N., G.L., N.P.; Software, S.P., T.S.; Visualization, S.P.; Supervision, T.S., G.L., M.F., N.P.; Writing-original draft, S.P.; Writing - review & editing S.P., G.L., N.P.

