## Supplementary material for "Leukocytes trigger activation of fibroblasts to remodel the extracellular matrix in the regeneration of the zebrafish larval tail fin": Supplemetal file

#### Title



### Supplementary figures

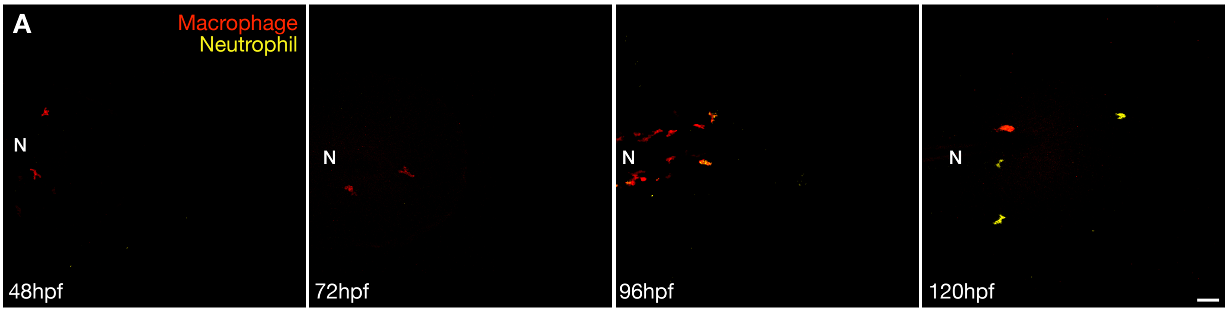


**Supplementary figure 1: Reduced and constant number of leukocytes in the amputated larvae**

**(A)** Snapshots of neutrophils (Lys:yellow) and macrophages (MPEG:red) at the caudal tail fin of unamputated zebrafish larvae between 48hpf and 120hpf indicated bottom left in Tg(LysDsRed; MPEG:GFP-caax) zebrafish larvae. *Maximum projection of 2-photon point laser scanning imaging. N: notochord. Scale bar 50µm.*

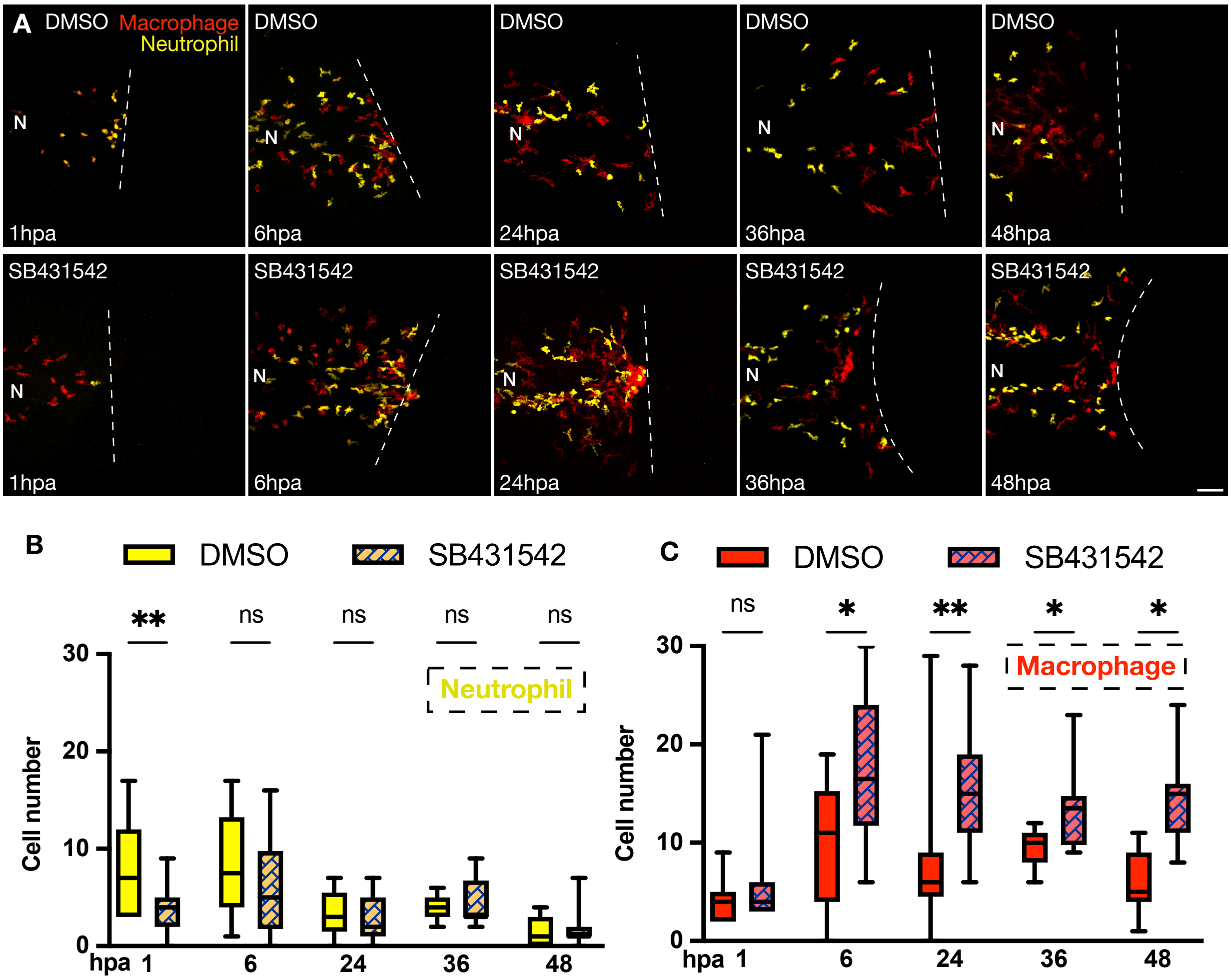


**Supplementary figure 2: TGFβ inhibition leads to accumulation of macrophages at the site of injury**

**(A)** Macrophages (MPEG; red) and neutrophils (Lys; yellow) at the site of injury from 1hpa to 48hpa indicated bottom left in DMSO (control) and SB431542 treated Tg(MPEG:GFP-caax; Lys:DsRed) zebrafish larvae. *Dashed white line indicates site of injury. Tail fin width maximum projection of 2-photon point laser scanning images. Scale bar 50µm.*

**(B)** Number of neutrophils at the site of injury between 1hpa and 48hpa in Tg(MPEG:GFP-caax; Lys:DsRed) zebrafish larvae treated with DMSO or SB431542. *Median ± min-max. Two independent experiments. 2way ANOVA to determine P values. ns - not significant,* $*P < 0.05$, $**P < 0.05$ *and* $***P < 0.001$.

**(C)** Number of macrophages at the site of injury between 1hpa and 48hpa in Tg(MPEG:GFP-caax; Lys:DsRed) zebrafish larvae treated with DMSO or SB431542. *Median ± min-max. Two independent experiments. 2way ANOVA to determine P values. ns - not significant,* $*P < 0.05$, $**P < 0.05$ *and* $***P < 0.001$.

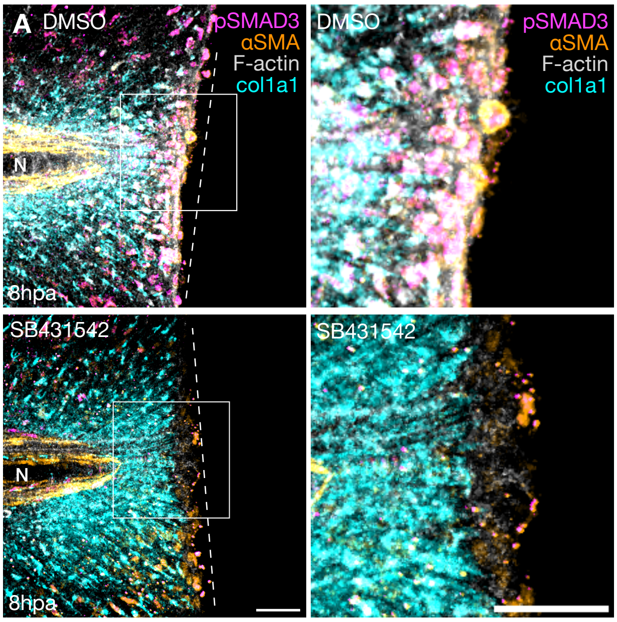


**Supplementary figure 3: pSMAD3 and αSMA expression at the site of injury are TGFβ-dependent**

**(A)** pSMAD3 (magenta), αSMA (orange), col1a1 (cyan) and F-actin (gray) stained by IHC at the site of injury in DMSO and SB431542 treated (indicated top left) wild-type zebrafish larvae at 2dpf 8hpa (bottom left). *Dashed white line indicates site of amputation. Posterior to the right, dorsal up. Tail fin width maximum projection of confocal images. Right panel: magnification of the boxed area. N: notochord. Scale bar 30µm.*

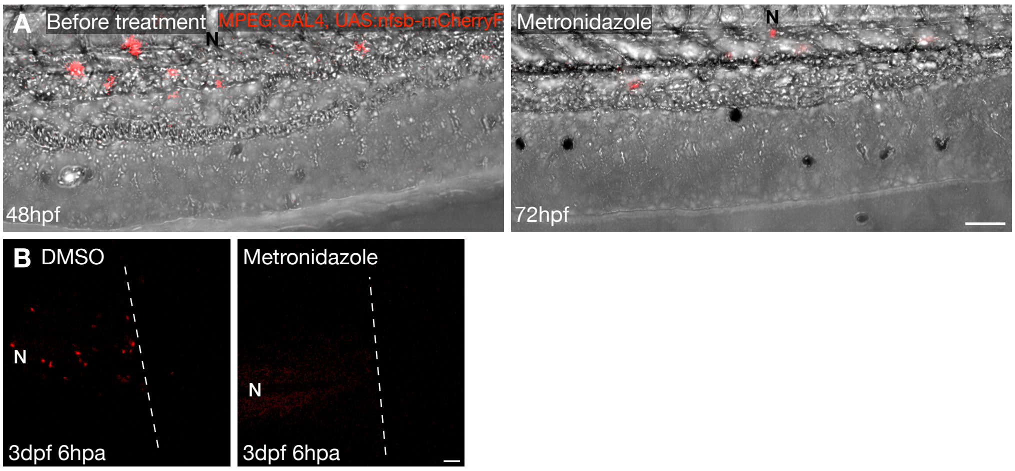


**Supplementary figure 4: Macrophage depletion by metronidazole in Tg(MPEG:GAL4, UAS:nfsb-mCherry)**

**(A, B)** DMSO or metronidazole treatment at 48hpf.

**(A)** Snapshots at 48hpf and 72hpf of the caudal hematopoietic tissue populated by macrophage (MPEG:red) in Tg(MPEG;GAL4, UAS:nfsb-mCherry) zebrafish larvae before (48hpf, left panel) and after (72hpf, right panel) metronidazole treatment. *Maximum projection of confocal images. N: notochord. Scale bar 50µm.*

**(B)** Macrophages (MPEG; red) at the site of injury at 3dpf 6hpa (indicated bottom left) in DMSO (control) and metronidazole treated Tg(MPEG;GAL4, UAS:nfsb-mCherry) zebrafish larvae. *Dashed white line indicates site of injury. N: notochord. Maximum projection of 2-photon point laser scanning images. Scale bar 50µm.*

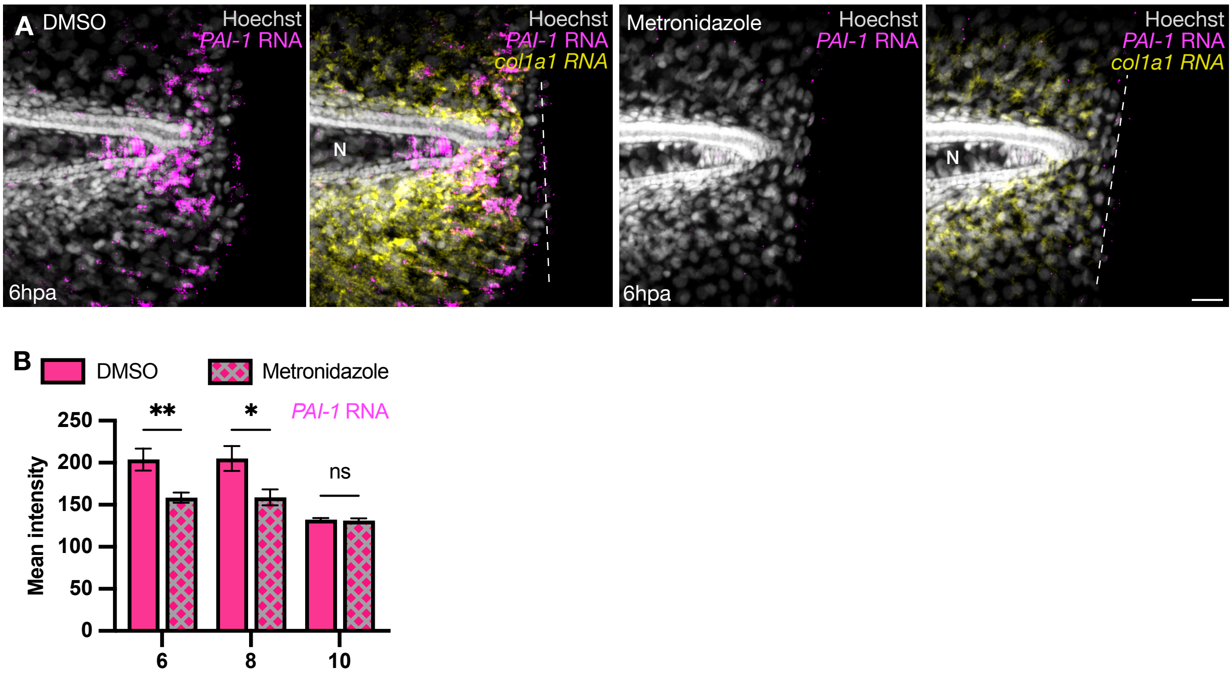


**Supplementary figure 5: Macrophage depletion leads to reduced *PAI-1* mRNA expression**

**(A)** *PAI-1* RNA (magenta), *col1a1* RNA (yellow) and nuclei (Hoescht in gray) at the site of injury in DMSO (control) and metronidazole treated Tg(MPEG:GAL4; UAS:nfsb-mCherry) zebrafish larvae at 3dpf 6hpa (indicated bottom left of the panel). *Dashed white line indicates site of injury. N:Notochord. Amputation at 3 dpf (instead of 2 dpf for all other experiments) for optimal macrophage depletion. Tail fin width average intensity projection of confocal images. Scale bar 20µm.*

**(B)** Mean intensity at site of injury of PAI-1 RNA HCR at the site of injury at 6, 8 and 10 hpa (see methods). *Two independent experiments. Mean ± SEM. 2way ANOVA to determine P values. ns - not significant,* *$P < 0.05$, **$P < 0.05$ *and* ***$P < 0.001$.

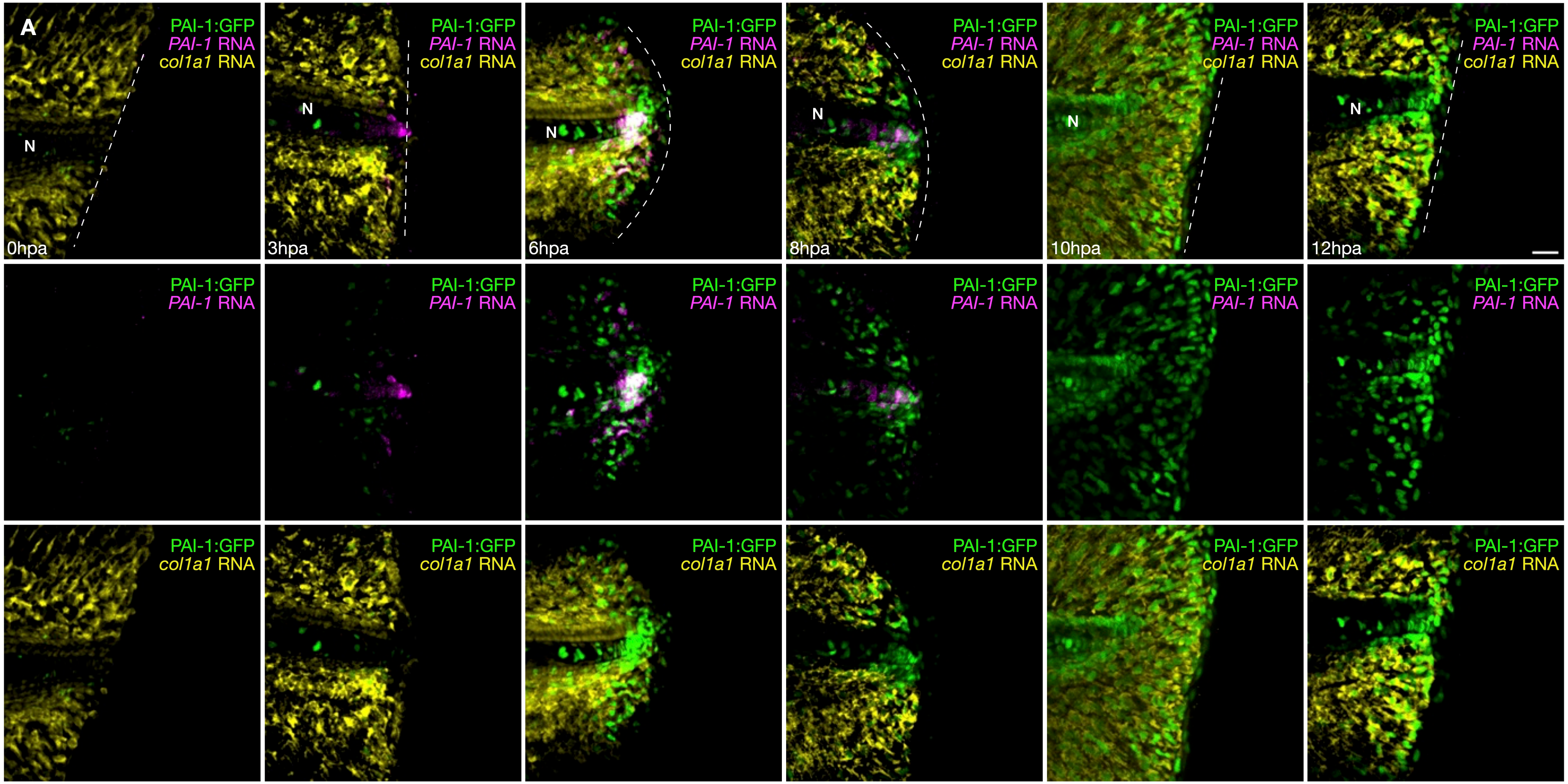



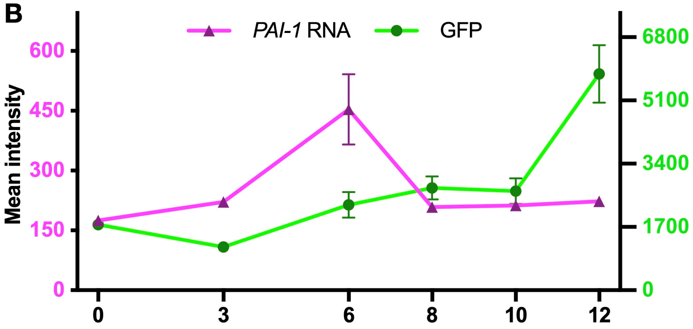



**Supplementary figure 6: *PAI-1* mRNA is transiently expressed at the site of injury, its expression profile is consistent with that of the transgenic reporter**

**(A)** *PAI-1* RNA (magenta) expression stained by HCR at the site of injury around PAI-1:GFP (green) nuclei and *col1a1* RNA (yellow) stained by HCR in PAI-1:H2B-GFP zebrafish larvae from 0hpa to 12hpa (indicated bottom left of panel). *Dashed white line indicates site of injury. Average projection of confocal images. Posterior to the right, dorsal up. N: notochord. Scale bar 20µm*

**(B)** Mean intensity of *PAI-1* RNA and PAI-1:GFP at the site of injury between 0 and 12hpa using HCR. *Two independent experiments. Mean ± SEM.*

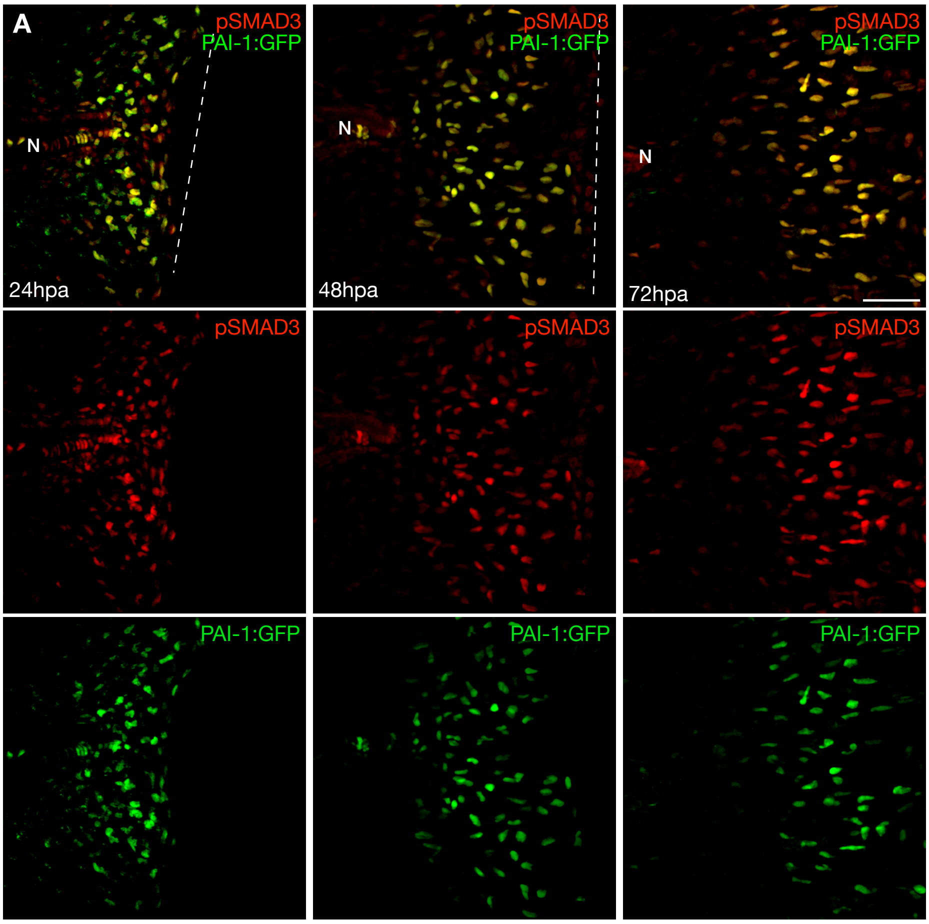


**Supplementary figure 7: PAI-1:$GFP^+$ cells are $pSMAD3^+$**

**(A)** PAI-1:GFP (green) and pSMAD3 (red) stained by IHC after caudal tail fin amputation in PAI-1:H2B-GFP larvae at 24hpa, 48hpa and 72hpa (indicated bottom left). *Posterior to the right, dorsal up. Dashed white line indicates site of injury. N: notochord. Tail fin width average projection of confocal images. N: notochord. Scale bar 40µm.*

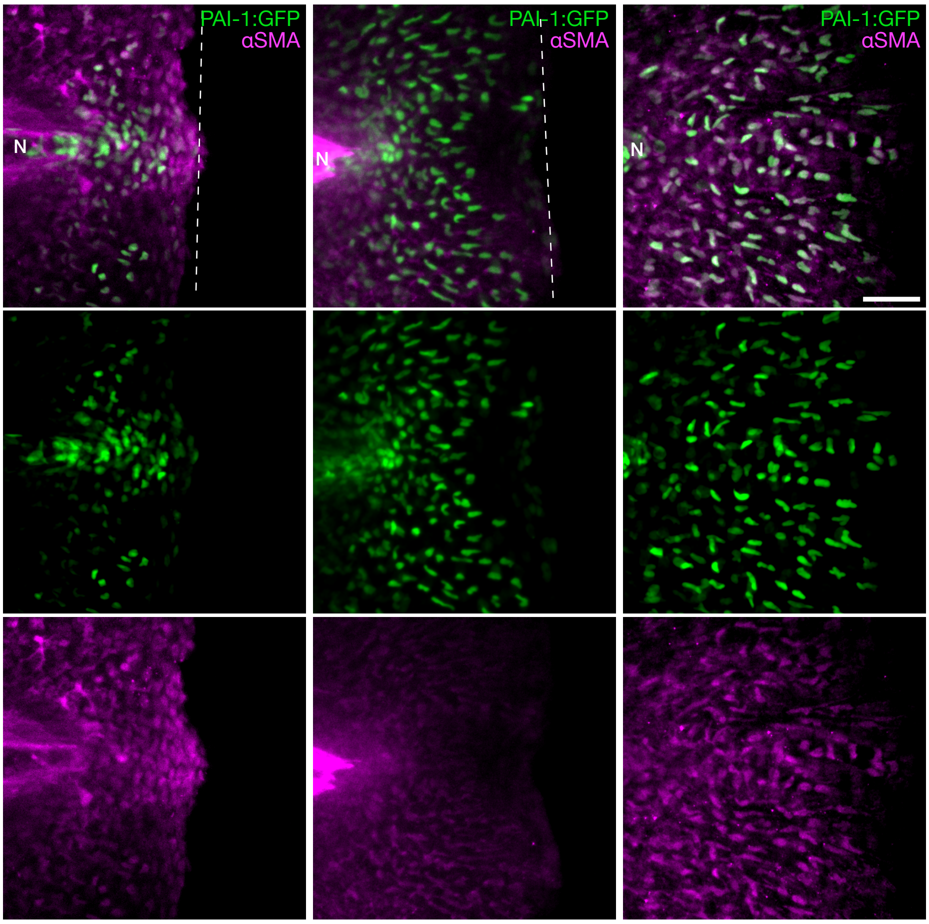


**Supplementary figure 8: PAI-1:GFP$^+$ cells express αSMA**

**(A)** PAI-1:GFP (green) and αSMA (magenta) stained by IHC after amputation in PAI-1:H2B-GFP larvae at 24hpa, 48hpa and 72hpa (indicated bottom left). *Dashed white line indicates site of injury. Posterior to the right, dorsal up. N: notochord. Tail fin width average projection of confocal images. Scale bar 40μm.*

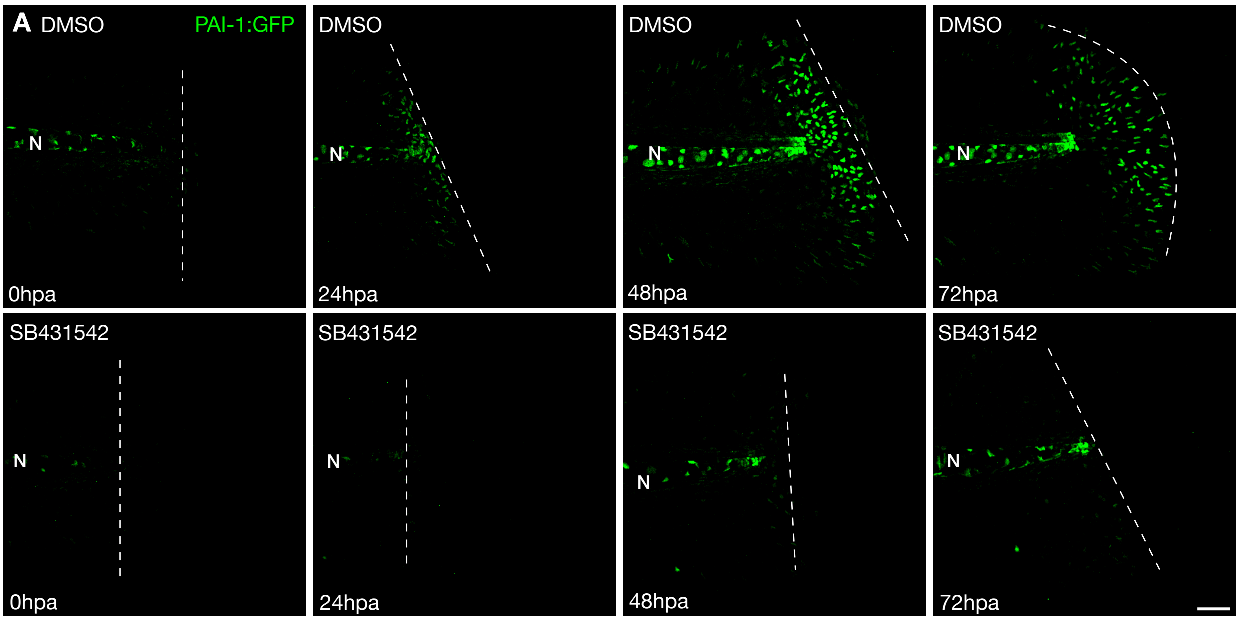



**Supplementary figure 9: Inhibition of TGFβ signalling impairs PAI-1 expression post amputation**

**(A)** PAI-1:H2B-$GFP^+$ (green) cells at the site of injury from 0hpa to 72hpa (indicated bottom left) in DMSO (control) and SB431542 (indicated top left) treated Tg(PAI-1:H2B-GFP) zebrafish larvae. *Dashed white line indicates site of injury. Posterior to the right, dorsal up. N: notochord. Tail fin width maximum projection of 2-photon point laser scanning images. Scale bar 50µm.*

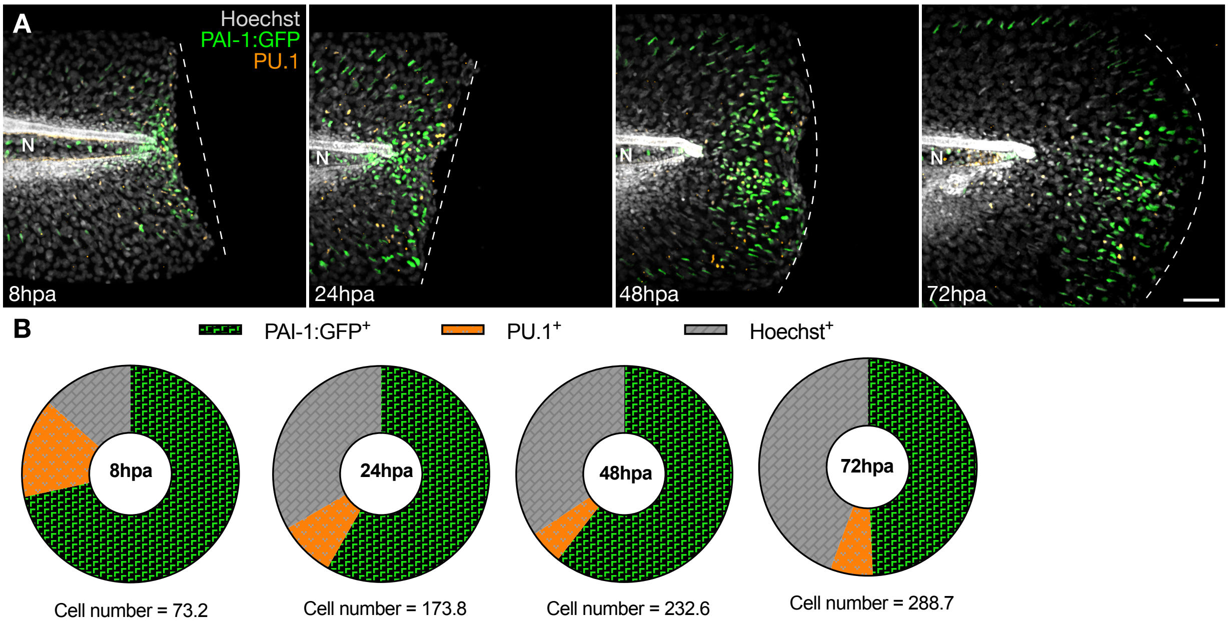


**Supplementary figure 10: Cell proliferation accounting for tissue growth mainly involves PAI-1:GFP$^-$ and PU.1$^-$ cells**

**(A)** PAI-1:GFP$^+$ (green), PU.1$^+$ (orange) stained by IHC and Hoechst (nuclei in gray) at the site of injury in PAI-1:H2B-GFP zebrafish larvae at 8hpa, 24hpa, 48hpa and 72hpa (indicated bottom left of panel). *Dashed white line indicates site of injury. Posterior to the right, dorsal up. N: notochord. Tail fin width maximum projection of confocal images. Scale bar 50µm.*

**(B)** PAI-1:GFP$^+$ and PU.1$^+$ cell fraction at the site of injury 8hpa, 24hpa, 48hpa and 72hpa (indicated center of donut). *Number of larvae = 7-8. Percentage of average cell number plotted. Average cell number at site of injury indicated below chart.*

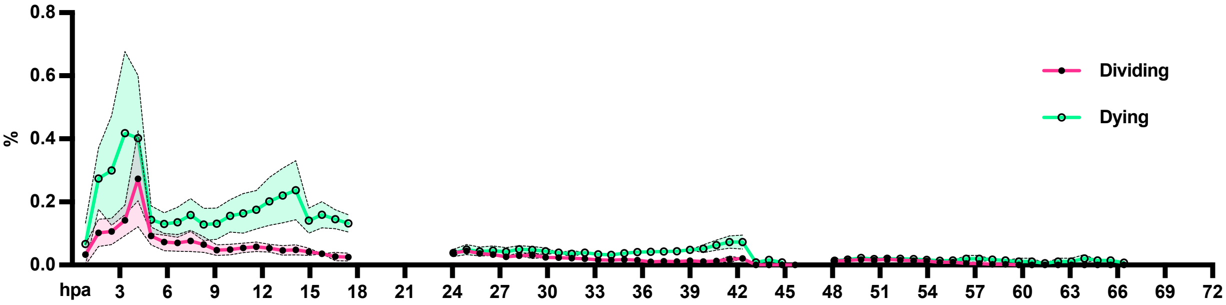


**Supplementary figure 11: The size of the PAI-1:GFP$^+$ population remains constant from 12hpa to 72hpa**

**(A)** Proliferation rate and death rate of PAI-1:GFP$^+$ cells overtime. C*ell division and death grouped over 300 minutes and averaged by PAI-1:GFP$^+$ cell number. 6-8 specimens for 24 hours. Mean ± SEM.*

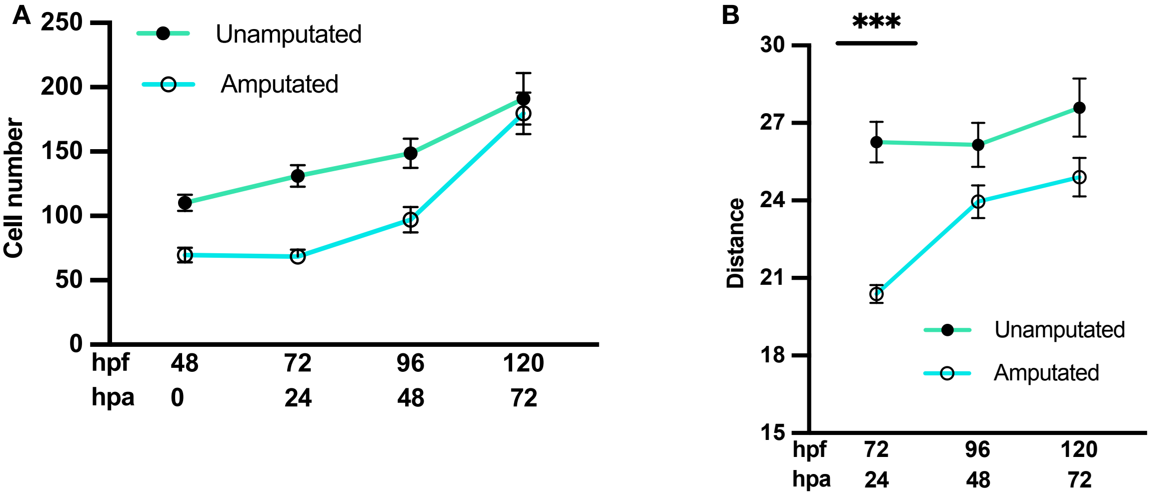


**Supplementary figure 12: Total cell number is similar in amputated and unamputated by 72hpa. Internuclear distance constant in unamputated increases in amputated to reach the control state.**

**(A, B)** Zebrafish larvae amputated at 48hpf.

**(A)** Number of cells and detection of cells posterior to the tip of the notochord in unamputated and amputated larvae overtime. *11-12 specimens per time point. Mean ± SEM.*

**(B)** Average internuclear distance between each cell and its neighbors in unamputated and amputated zebrafish larvae overtime. *Distance in μm. 11-12 specimens per time point. Mean ± SEM. 2way ANOVA to determine P values. ns - not significant,* *$P < 0.05$, **$P < 0.05$ *and* ***$P < 0.001$.

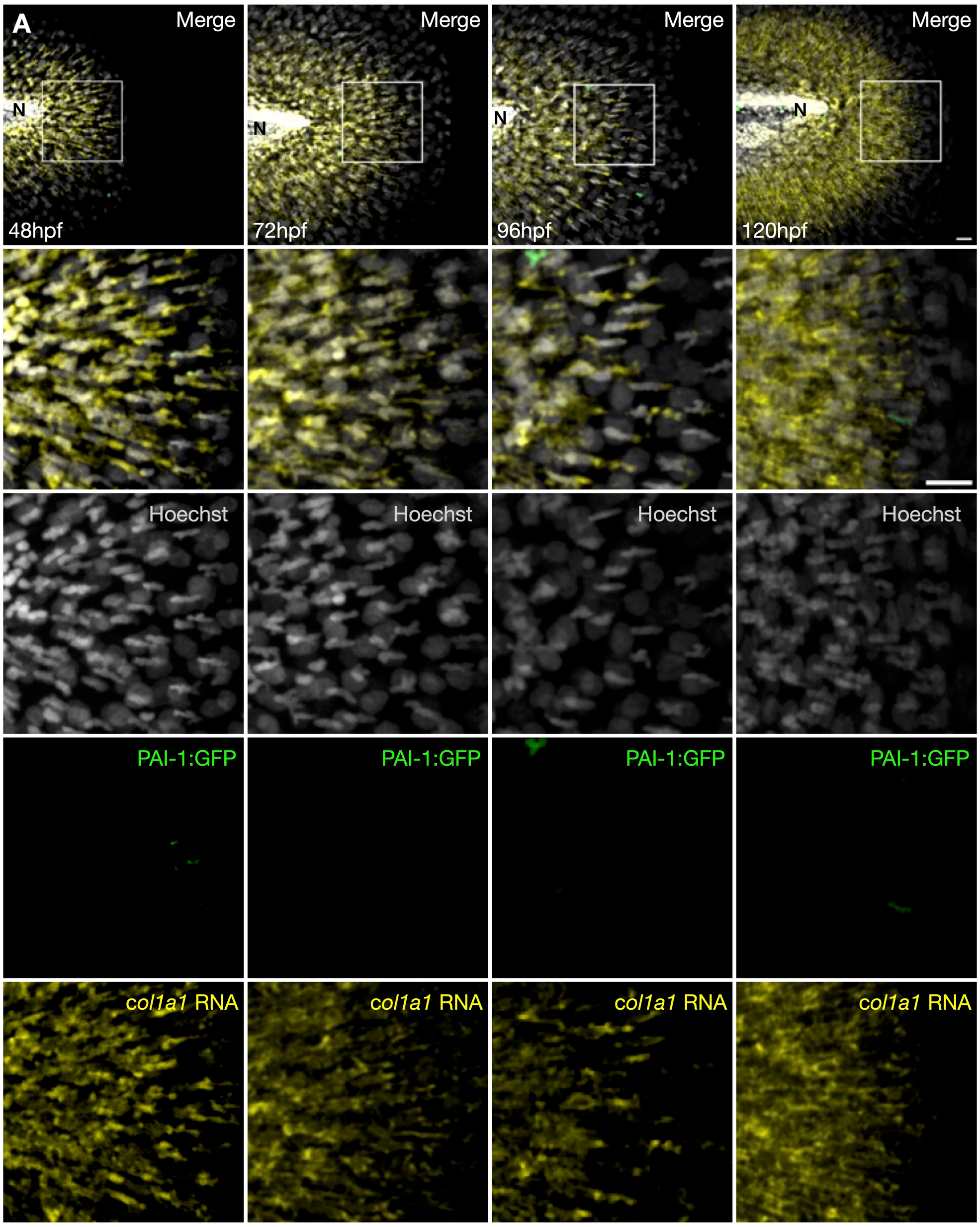


**Supplementary figure 13: PAI-1 reporter not detected in unamputated larvae. c*ol1a1* mRNA serves as a positive control.**

**(A)** *col1a1* RNA (yellow) expression stained by HCR, PAI-1:GFP reporter expression (green) and ubiquitous nuclear staining (gray) in unamputated PAI-1:H2B-GFP zebrafish larvae at 48hpf, 72hpf, 96hpf and 120hpf. *Tail fin width average projection of confocal image. Top panel shows low magnification. High magnification of the boxed area. Posterior to the right, dorsal up. N: notochord. Scale bar 20µm.*

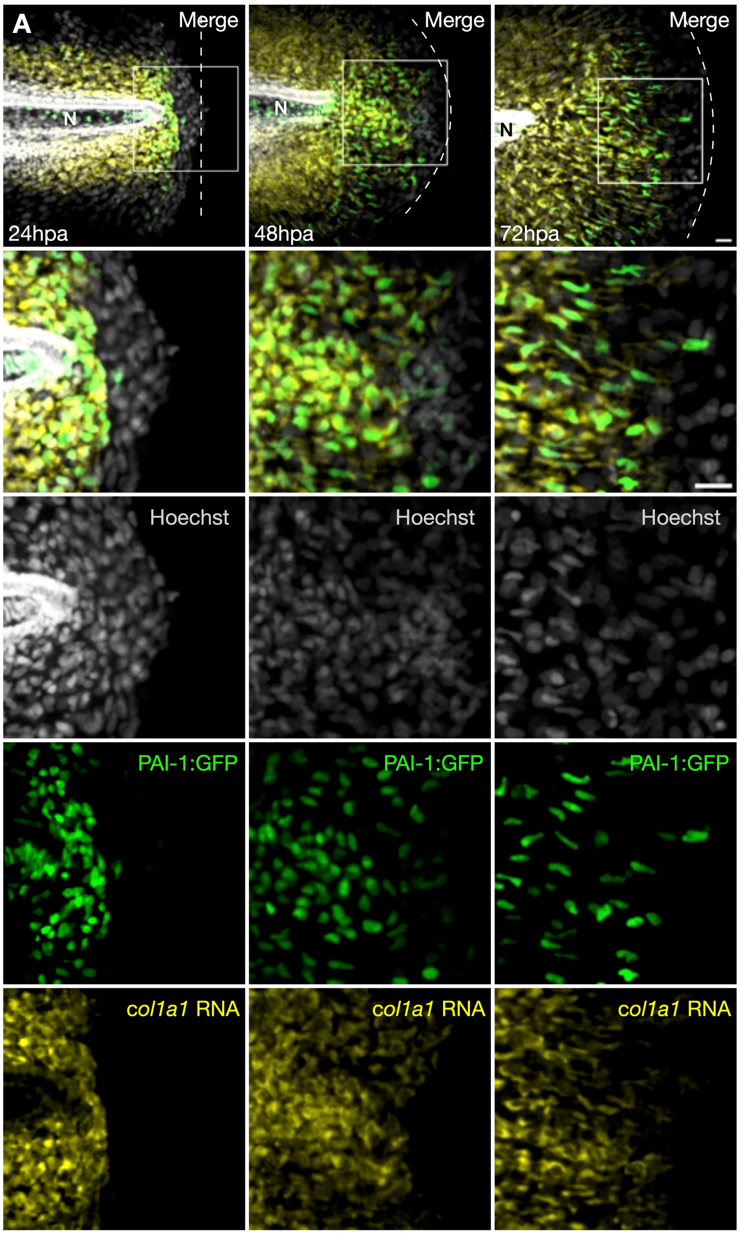


**Supplementary figure 14: PAI-1:GFP reporter stains a population of cells spreading over the regenerated tissue.**
**(A)** *col1a1* RNA (yellow) stained by HCR, PAI-1:GFP reporter expression (green) and ubiquitous nuclear staining (gray) in amputated PAI-1:H2B-GFP zebrafish larvae at 24hpa, 48hpa and 72hpa. *Tail fin width average projection of confocal image. Top panel shows low magnification. Dashed white line indicates site of injury. High magnification of the boxed area. Posterior to the right, dorsal up. N: notochord. Scale bar 20µm.*

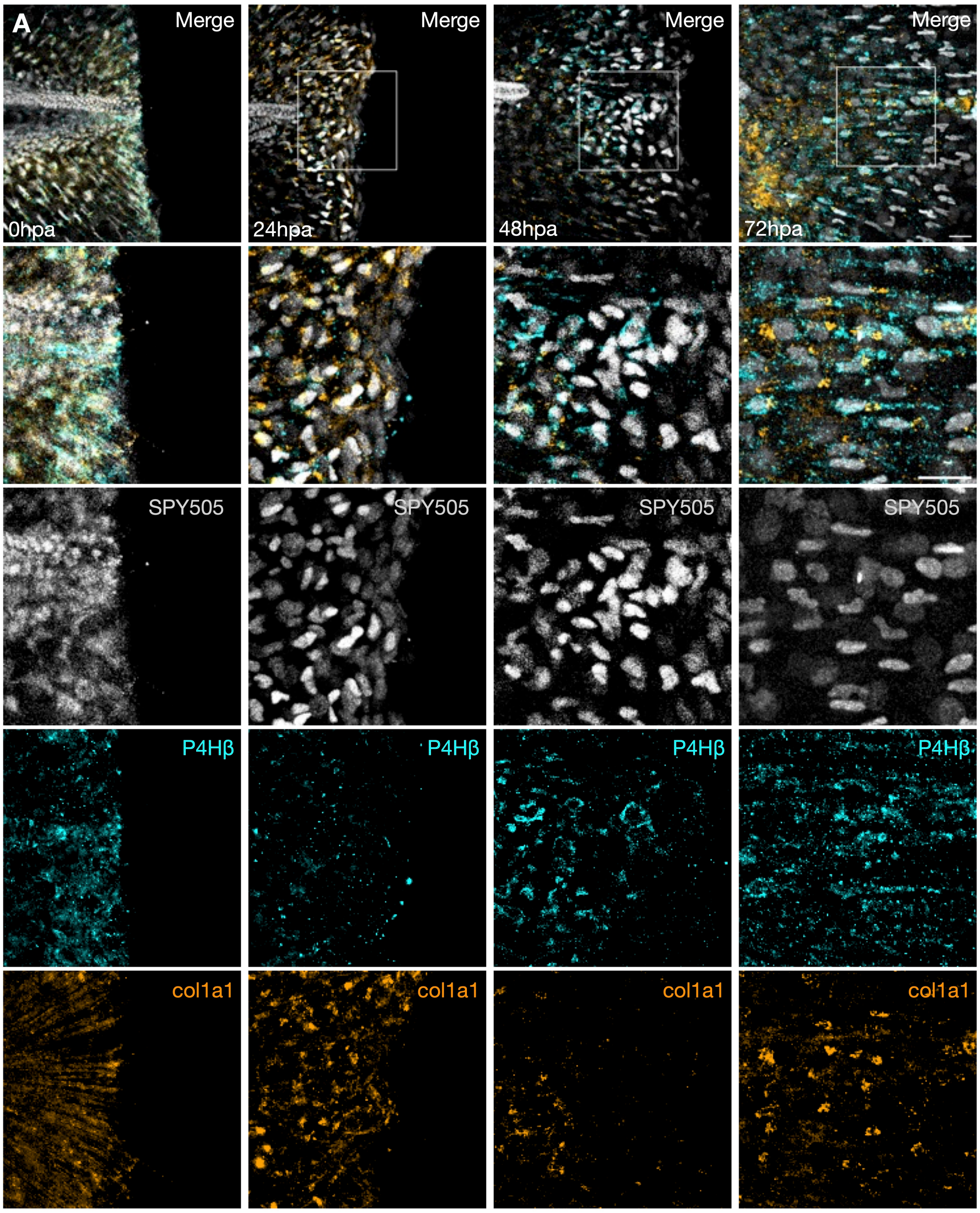


**Supplementary figure 15: Increased expression of P4Hβ and col1a1 from 24hpa onwards**

**(A)** P4Hβ (cyan) and col1a1 (orange) stained by IHC and ubiquitous nuclear staining (gray) in amputated PAI-1:H2B-GFP zebrafish larvae between 0hpa and 72hpa. *Tail fin width maximum projection of confocal image. Top panel shows low magnification. Dashed white line indicates site of injury. High magnification of the boxed area. Posterior to the right, dorsal up. N: notochord. Scale bar 20μm.*

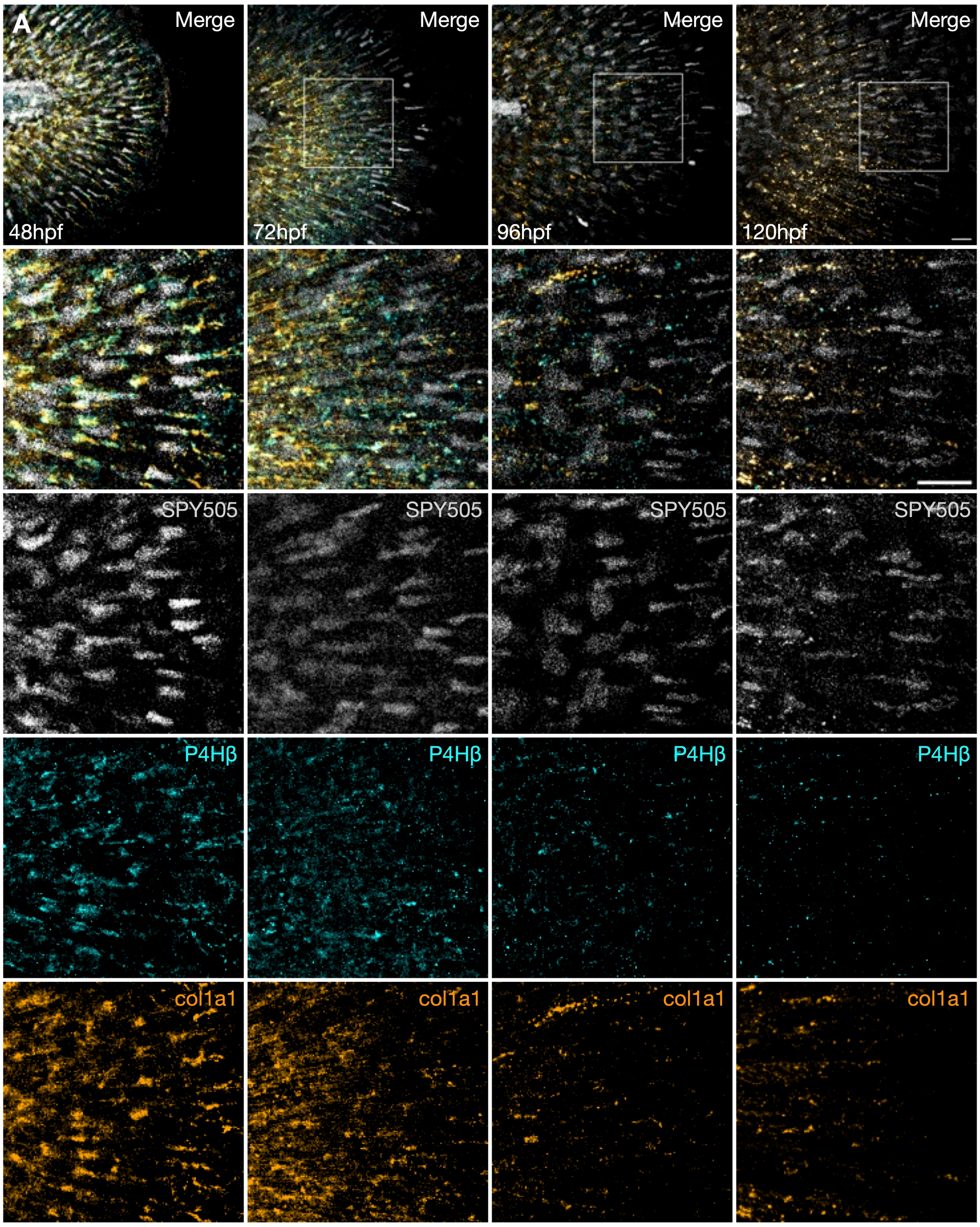


**Supplementary figure 16: P4Hβ expression remains low in the unamputated larvae.**

**(A)** P4Hβ (cyan) and col1a1 (orange) stained by IHC and ubiquitous nuclear staining (gray) in unamputated PAI-1:H2B-GFP zebrafish larvae at 48hpf, 72hpf, 96hpf and 120hpf. *Tail fin width maximum projection of confocal image. Top panel shows low magnification. Boxed area shows high magnification. Posterior to the right, dorsal up. N: notochord. Scale bar 20μm.*

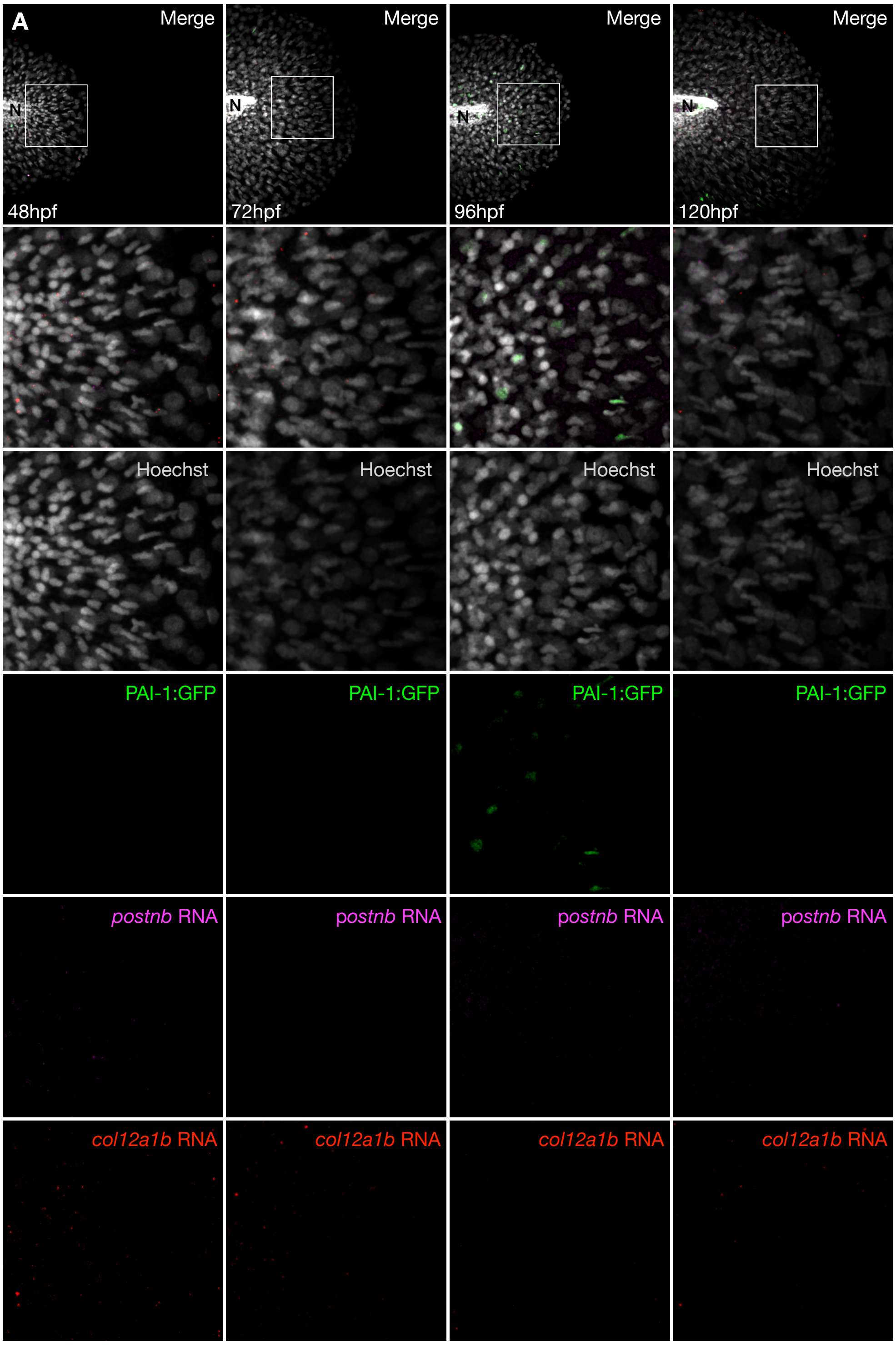


**Supplementary figure 17: Low col12a1b expression and no PAI-1:GFP and *postnb* in the unamputated larvae.**

**(A)** *postnb* RNA (magenta) and *col12a1b* RNA (red) stained by HCR, by PAI-1:GFP reporter expression (green) and nuclear ubiquitous staining (gray) in PAI-1:H2B-GFP zebrafish larvae at 48hpf, 72hpf, 96hpf and 120hpf. Fiji’ *Spectral unmixing was applied between Hoechst and postnb (Alexa 546) channels to limit fluorescence crosstalk. Tail fin width average projection of confocal image. Top panel shows low magnification. High magnification of the boxed area. Posterior to the right, dorsal up. N: notochord. Scale bar 20µm.*

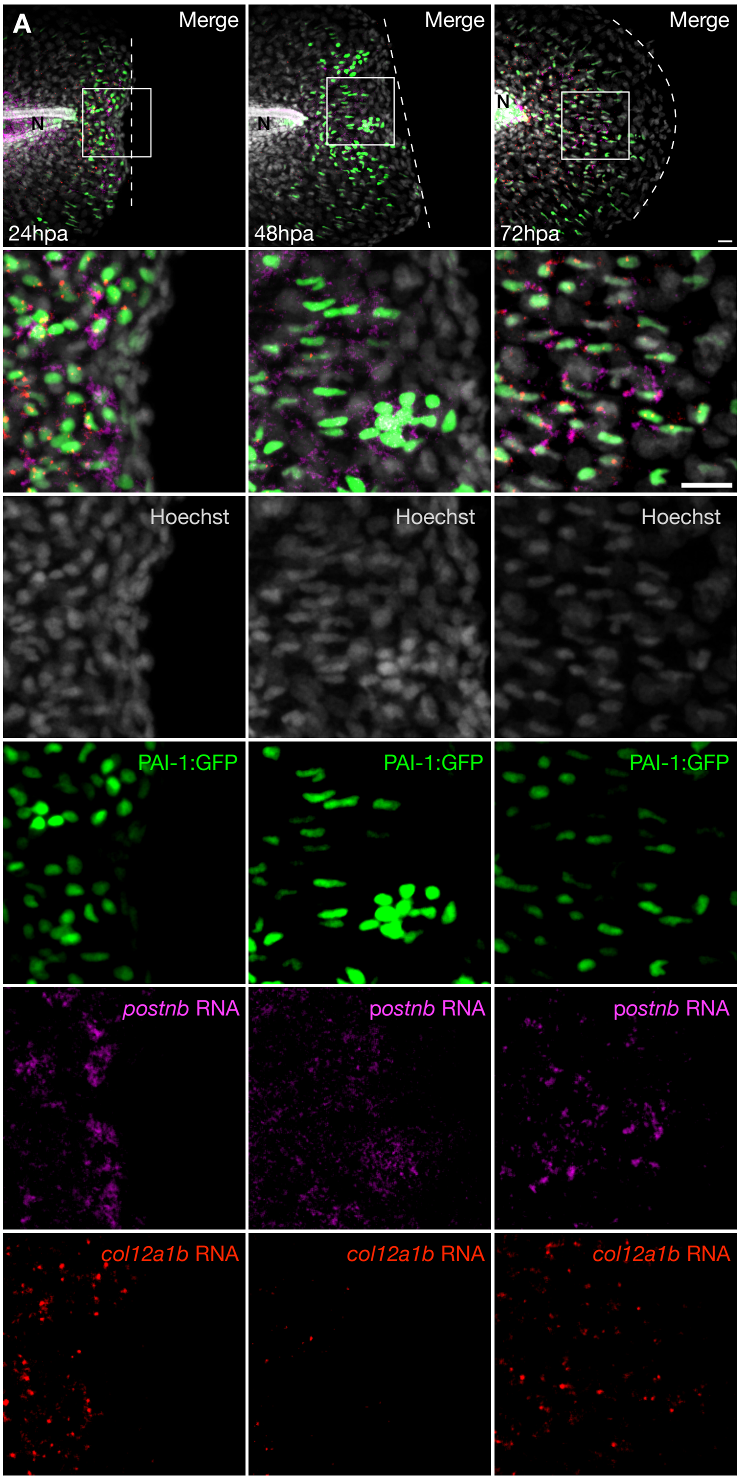


**Supplementary figure 18: Col12a1b, postnb and PAI-1:GFP are expressed in the regenerating tissue**

**(A)** *postnb* RNA (magenta) and *col12a1b* RNA (red) stained by HCR, PAI-1:GFP reporter expression (green) and ubiquitous nuclear staining (gray) in PAI-1:H2B-GFP amputated larvae at 24hpa, 48hpa and 72hpa. *Fiji’ Spectral unmixing was applied between Hoechst and postnb (Alexa 546) channels to limit fluorescence crosstalk. Tail fin width average projection of confocal image. Top panel shows low magnification. Dashed white line indicates site of injury. Posterior to the right, dorsal up. N: notochord. Scale bar 20µm.*

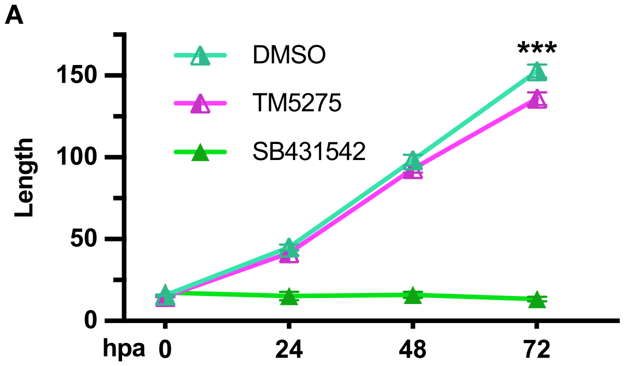



**Supplementary figure 19: Tail fin regrowth is abolished upon TGFβ signalling inhibition and impaired upon PAI-1 activity inhibition**

**(A)** Tail fin length at 0hpa, 24hpa, 48hpa and 72hpa in DMSO, TM5275 and SB431542 treated wild-type zebrafish larvae. *Mean ± SEM. 70 (control), 84 (TM5275) and 9 (SB431542) specimens used per time point.*

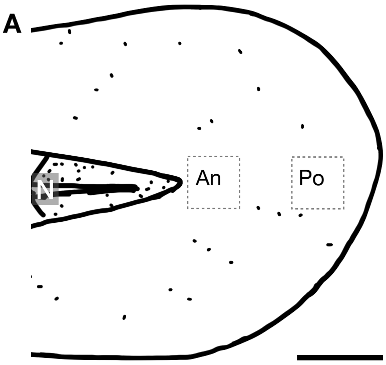


**Supplementary figure 20: Imaged volume in the zebrafish larval tail fin at 5dpf.**

**(A)** *N: notochord, An: Anterior imaging area, Po: Posterior imaging area. Drawing adapted from Kimmel et al (1995). Scale bar 100µm.*

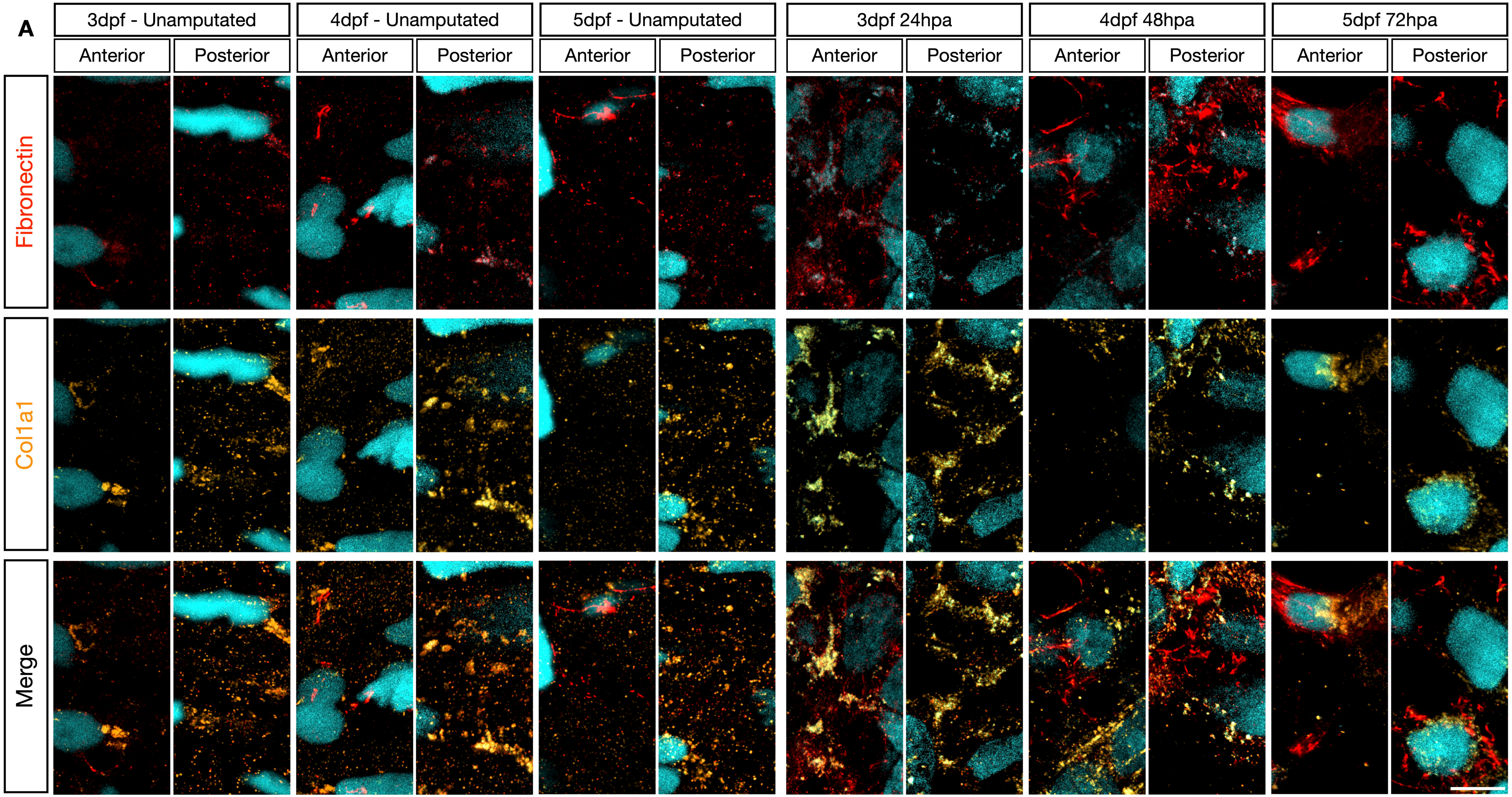



**Supplementary figure 21: Texture of Fibronectin and Col1a1 by STED imaging**

**(A)** Fibronectin (red) and Col1a1 (orange) stained by IHC and ubiquitous nuclear staining (SPY505:cyan) in unamputated (3dpf, 4dpf and 5dpf) wild-type larvae and amputated (24hpa, 48hpa and 72hpa) wild-type larvae. *Developmental stage indicated top. Anterior and posterior imaged fields described in Fig S20. 3µm maximum projection of STED images. Scale bar - 5µm.*

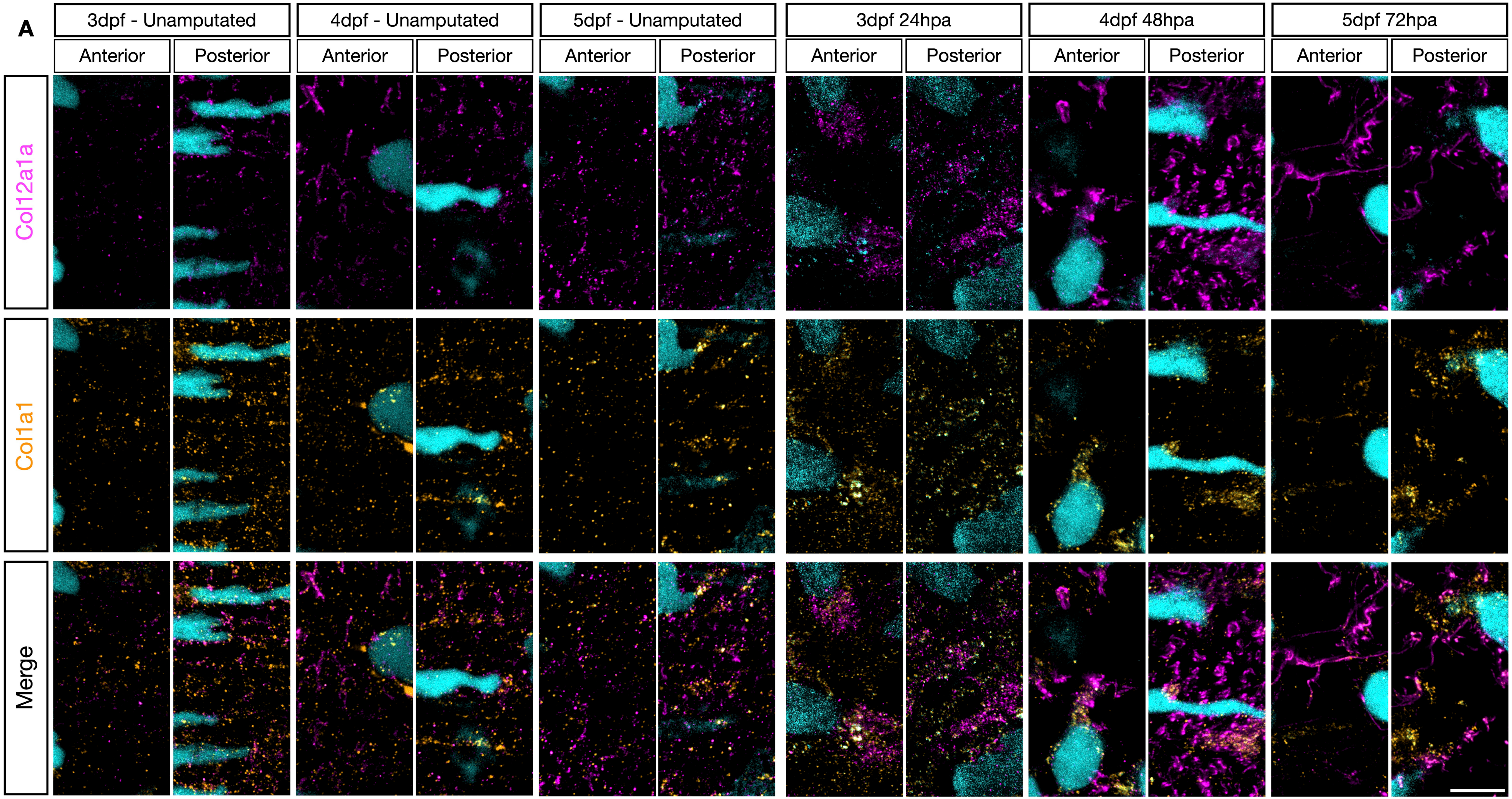


**Supplementary figure 22: Texture of Col12a1a and Col1a1 by STED imaging**

**(A)** Col12a1a (magenta) and Col1a1 (orange) stained by IHC and ubiquitous nuclear staining (SPY505:cyan) in in unamputated (3dpf, 4dpf and 5dpf) wild-type larvae and amputated (24hpa, 48hpa and 72hpa) wild-type larvae. *Developmental stage indicated top. Anterior and posterior imaged fields described in Fig S20. 3µm maximum projection of STED images. Scale bar - 5µm.*

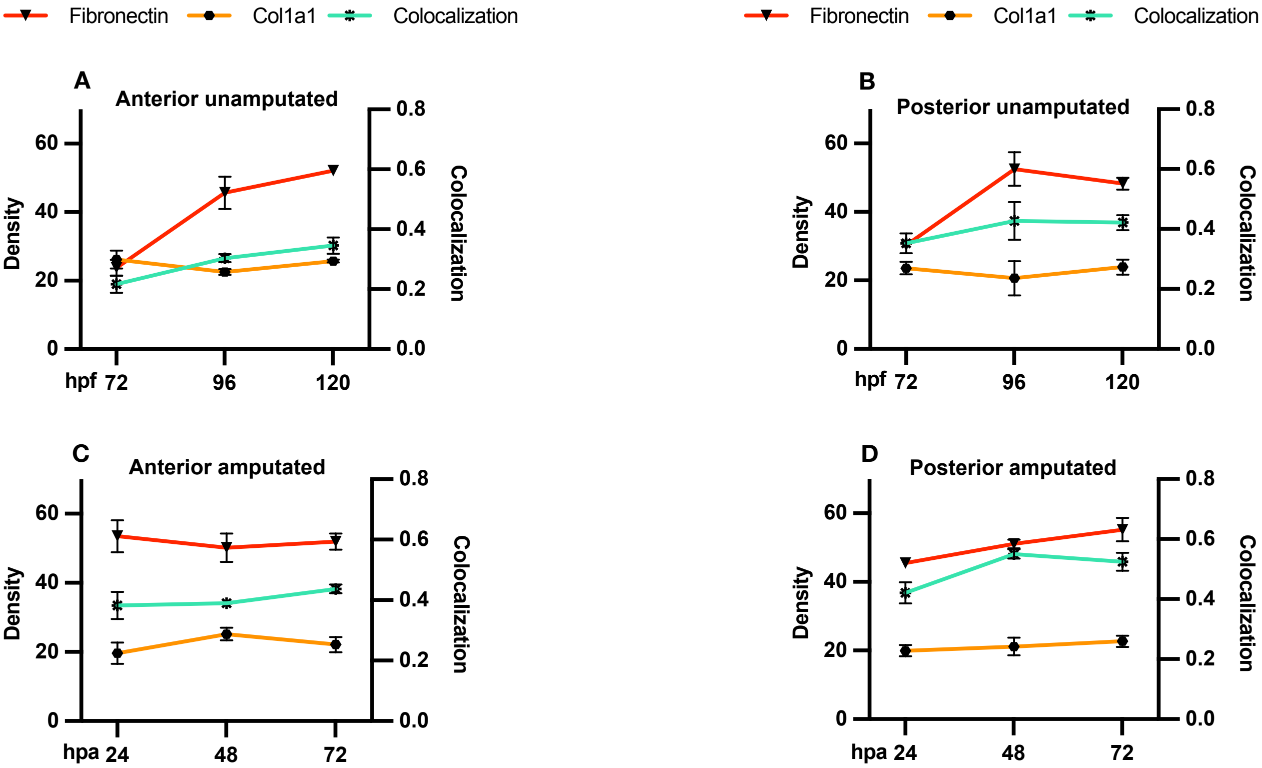


**Supplementary figure 23: Fibronectin density is increased in regenerating tissue**

**(A)** Density of fibronectin and col1a1 (plotted on left Y-axis) and their colocalization (plotted on right Y-axis) in the anterior portion (as described in Fig S20) of unamputated tail fin at 72, 96 and 120hpf imaged by STED microscopy. *Mean ± SEM. 3-4 specimens imaged per timepoint.*

**(B)** Density of fibronectin and col1a1 (plotted on left Y-axis) and their colocalization (plotted on right Y-axis) in the posterior portion (as described in Fig S20) of unamputated tail fin at 72, 96 and 120hpf imaged by STED microscopy. *Mean ± SEM. 3-4 specimens imaged per timepoint.*

**(C)** Density of fibronectin and col1a1 (plotted on left Y-axis) and their colocalization (plotted on right Y-axis) in the anterior portion (as described in Fig S20) of amputated tail fin at 24, 48 and 72hpa imaged by STED microscopy. *Mean ± SEM. 3-4 specimens imaged per timepoint.*

**(D)** Density of fibronectin and col1a1 (plotted on left Y-axis) and their colocalization (plotted on right Y-axis) in the posterior portion (as described in Fig S20) of amputated tail fin at 24, 48 and 72hpa imaged by STED microscopy. *Mean ± SEM. 3-4 specimens imaged per timepoint.*

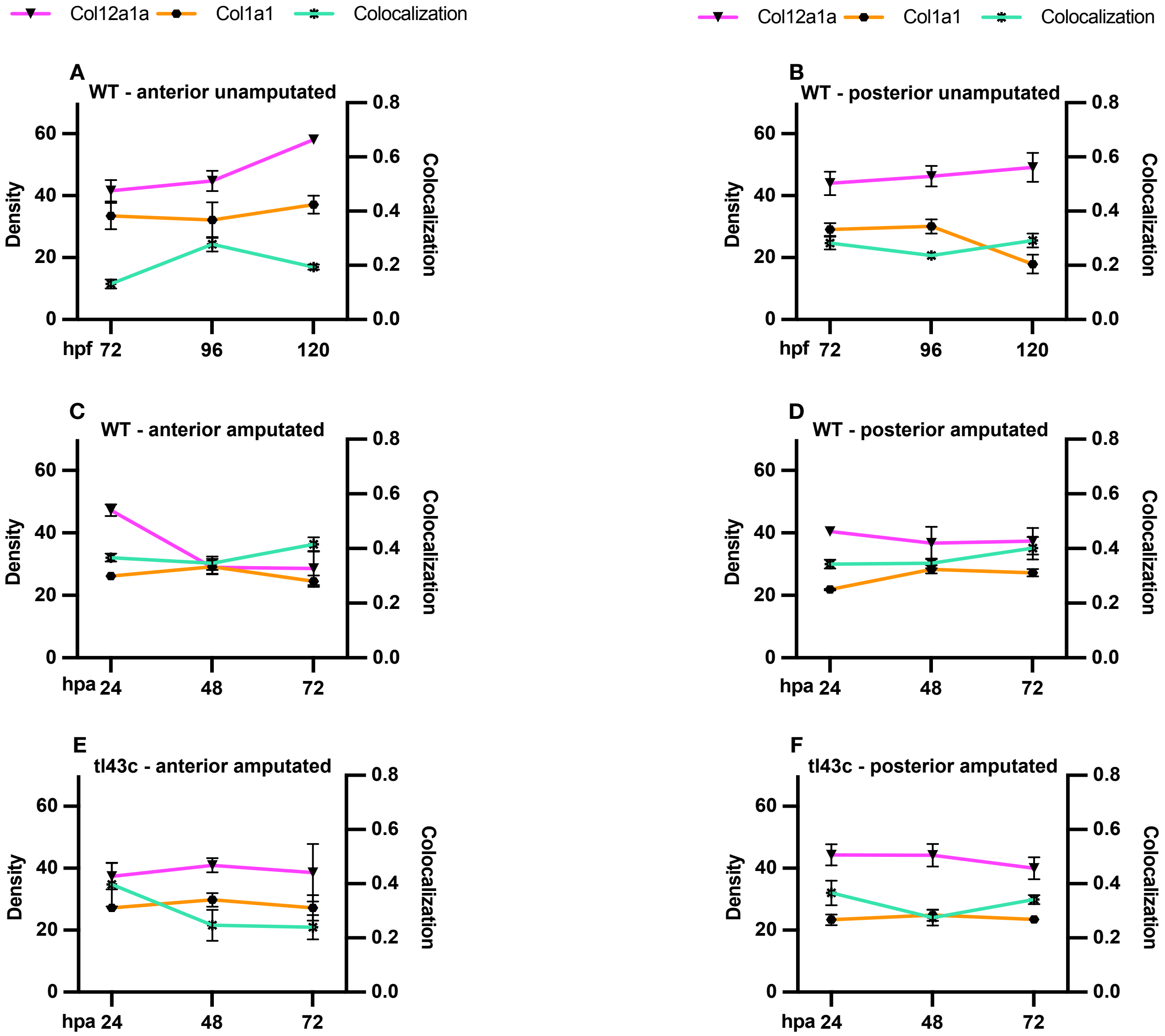



**Supplementary figure 24: Collagen density is not affected in Fibronectin mutants**

**(A)** Density of col12a1a and col1a1 (plotted on left Y-axis) and their colocalization (plotted on right Y-axis) in the anterior portion (as described in Fig S20) of wild-type unamputated tail fin at 72, 96 and 120hpf imaged by STED microscopy. *Mean ± SEM. 3-4 specimens imaged per timepoint.*

**(B)** Density of col12a1a and col1a1 (plotted on left Y-axis) and their colocalization (plotted on right Y-axis) in the posterior portion (as described in Fig S20) of wild-type unamputated tail fin at 72, 96 and 120hpf imaged by STED microscopy. *Mean ± SEM. 3-4 specimens imaged per timepoint.*

**(C)** Density of col12a1a and col1a1 (plotted on left Y-axis) and their colocalization (plotted on right Y-axis) in the anterior portion (as described in Fig S20) of wild-type amputated tail fin at 24, 48 and 72hpa imaged by STED microscopy. *Mean ± SEM. 3-4 specimens imaged per timepoint.*

**(D)** Density of col12a1a and col1a1 (plotted on left Y-axis) and their colocalization (plotted on right Y-axis) in the posterior portion (as described in Fig S20) of wild-type amputated tail fin at 24, 48 and 72hpa imaged by STED microscopy. *Mean ± SEM. 3-4 specimens imaged per timepoint.*

**(E)** Density of col12a1a and col1a1 (plotted on left Y-axis) and their colocalization (plotted on right Y-axis) in the anterior portion (as described in Fig S20) of tl43c mutant (fibronectin mutant) amputated tail fin at 24, 48 and 72hpa imaged by STED microscopy. *Mean ± SEM. 3-4 specimens imaged per timepoint.*

**(F)** Density of col12a1a and col1a1 (plotted on left Y-axis) and their colocalization (plotted on right Y-axis) in the posterior portion (as described in Fig S20) of tl43c mutant (fibronectin mutant) amputated tail fin at 24, 48 and 72hpa imaged by STED microscopy. *Mean ± SEM. 3-4 specimens imaged per timepoint.*

**A**

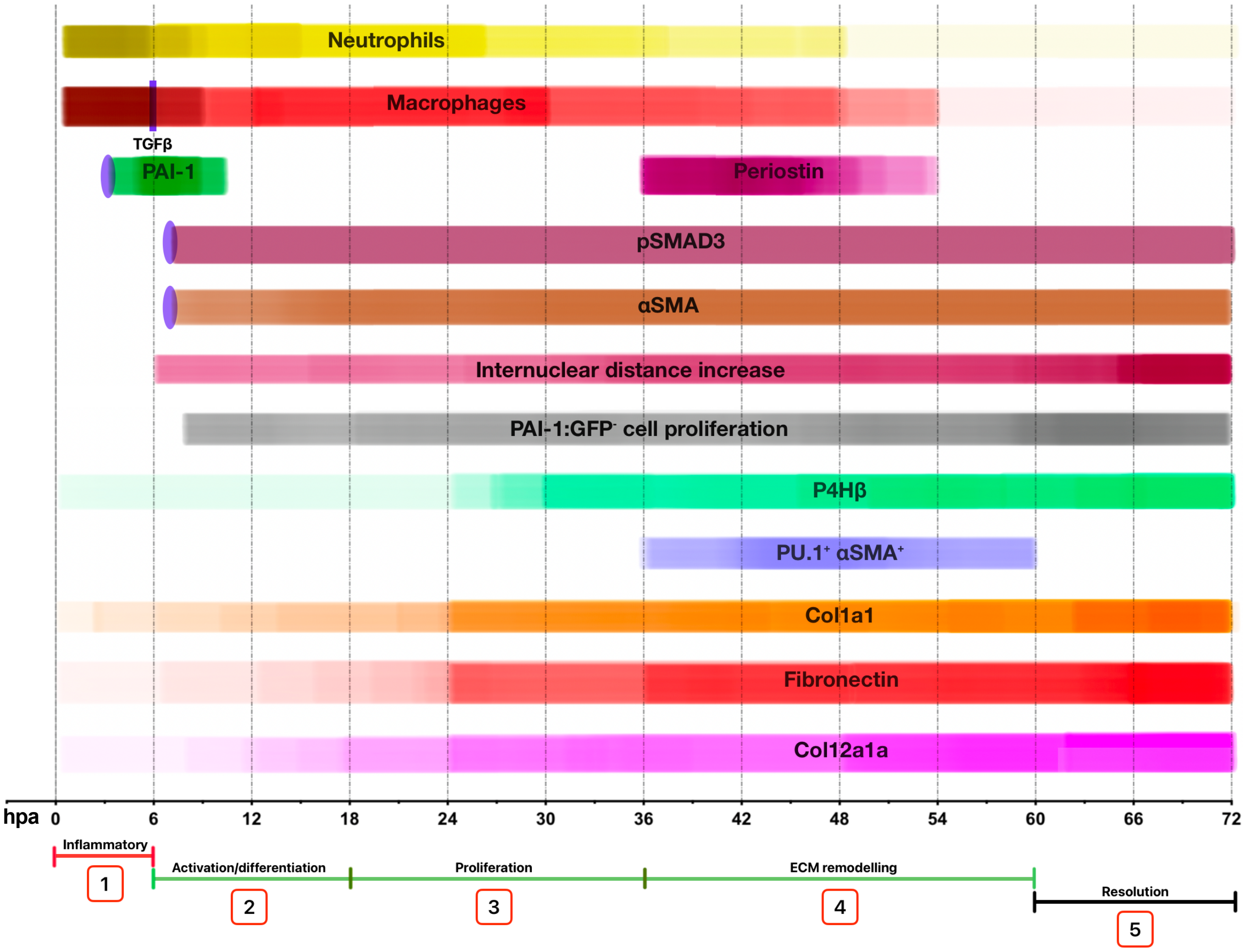


**Supplementary figure 25: Five phases characterised by changes in cell dynamics, signalling activities and ECM dynamics**

**(A)** Dynamics of tail fin regeneration in the zebrafish larvae. Amputation of the zebrafish larval tail fin leads to an inflammatory phase, identified by the recruitment of leukocytes to the site of injury. Macrophages undergo behavioural changes, express TGFβ activating pSMAD3$^+$ αSMA$^+$ PAI-1$^+$ fibroblast initiating the regenerative phase. P4Hβ is expressed simultaneously to *col1a1 and col12a1b* RNA. PAI-1:GFP$^+$ cells are not responsible for repopulating the tail fin. *Periostinb* is exclusively expressed in amputated larvae by PAI-1:GFP$^+$ fibroblasts. PU.1$^+$ αSMA$^+$ cells appear at the site of injury at the same time as PAI-1:GFP$^+$ *periostinb*$^+$ fibroblasts. ECM expression correlates with an increase in internuclear distance. Col1a1, fibronectin and col12a1a evolves from a punctate type to a fibrillar type texture during the regenerative process. When regeneration is completed, the fibrillar texture remains and differs from the punctate type texture observed at the same stage in unamputated larvae.

### Supplementary movie legends

Supplementary movie 1 -15: Live imaging, 3D rendering and scenario with Mov-It software
Supplementary movie 16 - 24: STED imaging, 3D projection on Fiji

**Supplementary movie 1**: **Leukocyte dynamics at the site of injury between 0 - 18 hours post amputation (hpa) at 2 days post fertilization (dpf).**
Neutrophils (Lys:DsRed, yellow) and macrophages (MPEG:GFP-caax, red) at the site of injury. *2-photon point laser scanning microscopy. 3D rendering of tail fin width. Time interval between volumes, 2.5 minutes. 18 hours 26 minutes timelapse duration. A - Anterior, V - Ventral, D - Dorsal, P - Posterior, N - Notochord. White line indicates the cut*

**Supplementary movie 2**: **Leukocyte tracking at the site of injury between 0 - 18 hours post amputation (hpa) at 2 days post fertilization (dpf).**
Neutrophils (Lys:DsRed, yellow) and macrophages (MPEG:GFP-caax, red) at the site of injury. *2-photon point laser scanning microscopy. 3D rendering of tail fin width. Time interval between volumes, 2.5 minutes. 18 hours 26 minutes timelapse duration. A - Anterior, V - Ventral, D - Dorsal, P - Posterior, N - Notochord. White line indicates the cut. Manual tracking.*

**Supplementary movie 3**: **Leukocyte dynamics at the site of injury between 24 - 44hpa.**
Neutrophils (Lys:DsRed, yellow) and macrophages (MPEG:GFP-caax, red) at the site of injury. *2-photon point laser scanning live microscopy. 3D rendering of tail fin width. Time interval between volumes, 2.5 minutes. 20 hours 16 minutes timelapse duration. A - Anterior, V - Ventral, D - Dorsal, P - Posterior, N - Notochord. White line indicates the cut.*

**Supplementary movie 4**: **Tracked leukocytes at the site of injury between 24 - 44hpa.**
Neutrophils (Lys:DsRed, yellow) and macrophages (MPEG:GFP-caax, red) at the site of injury. *2-photon point laser scanning microscopy. 3D rendering of tail fin width. Time interval between volumes, 2.5 minutes. 20 hours 16 minutes timelapse duration. A - Anterior, V - Ventral, D - Dorsal, P - Posterior, N - Notochord. White line indicates the cut. Manual tracking*

**Supplementary movie 5**: **Leukocyte dynamics at the site of injury between 48 - 66hpa.**
Neutrophils (Lys:DsRed, yellow) and macrophages (MPEG:GFP-caax, red) at the site of injury. *2-photon point laser scanning live microscopy. 3D rendering of tail fin width. Time interval between volumes, 2.5 minutes. 17 hours 40 minutes timelapse duration. A - Anterior, V - Ventral, D - Dorsal, P - Posterior, N - Notochord. White line indicates the cut.*

**Supplementary movie 6**: **Tracked leukocytes at the site of injury between 48 - 66hpa.**
Neutrophils (Lys:DsRed, yellow) and macrophages (MPEG:GFP-caax, red) at the site of injury. *2-photon point laser scanning point laser scanning microscopy. 3D rendering of tail fin width. Time interval between volumes, 2.5 minutes. 17 hours 40 minutes timelapse duration. A - Anterior, V - Ventral, D - Dorsal, P - Posterior, N - Notochord. White line indicates the cut. Manual tracking.*

**Supplementary movie 7**: **PAI-1$^+$ cells-macrophages interaction at 2dpf 6hpa.**
PAI-1:GFP (PAI-1:H2B-GFP, green) and macrophages (MFAP4:mCherryF, red) at the site of injury between 0 - 24hpa. *2-photon point laser scanning microscopy. 3D rendering of tail fin width. Time interval between volumes, 5 minutes. 23 hours 10 minutes timelapse duration. A - Anterior, V - Ventral, D - Dorsal, P - Posterior, N - Notochord. White line indicates the cut.*

**Supplementary movie 8**: **Tracked PAI-1$^+$ cells surrounded by macrophages between 0hpa - 24hpa.**
PAI-1:GFP (PAI-1:H2B-GFP, green) and macrophages (MFAP4:mCherryF, red) at the site of injury between 0 - 24hpa. *2-photon point laser scanning microscopy. 3D rendering of tail fin width. Time interval between volumes, 50 minutes. 23*

*hours 10 minutes timelapse duration. A - Anterior, V - Ventral, D - Dorsal, P - Posterior, N - Notochord. White line indicates the cut. Manual validation of Mov-It tracking.*

**Supplementary movie 9**: **PAI-$1^+$ cells and macrophage dynamics between 24 - 48hpa.**
PAI-1:GFP (PAI-1:H2B-GFP, green) and macrophages (MFAP4:mCherryF, red) at the site of injury. *2-photon point laser scanning live microscopy. 3D rendering of tail fin width. Time interval between volumes, 5 minutes. 23 hours 40 minutes timelapse duration. A - Anterior, V - Ventral, D - Dorsal, P - Posterior, N - Notochord. White line indicates the cut.*

**Supplementary movie 10**: **Tracked PAI-$1^+$ cells and macrophages between 24 - 48hpa.**
PAI-1:GFP (PAI-1:H2B-GFP, green) and macrophages (MFAP4:mCherryF, red) at the site of injury between 0 - 24hpa. *2-photon point laser scanning live microscopy. 3D rendering of tail fin width. Time interval between volumes, 50 minutes. 23 hours 40 minutes timelapse duration. A - Anterior, V - Ventral, D - Dorsal, P - Posterior, N - Notochord. White line indicates the cut. Manual validation of Mov-It tracking.*

**Supplementary movie 11**: **PAI-$1^+$ cells-macrophages interactions between 48 - 65hpa.**
PAI-1:GFP (PAI-1:H2B-GFP, green) and macrophages (MFAP4:mCherryF, red) at the site of injury. *2-photon point laser scanning live microscopy. 3D rendering of tail fin width. Time interval between volumes, 5 minutes. 17 hours 15 minutes timelapse duration. A - Anterior, V - Ventral, D - Dorsal, P - Posterior, N - Notochord. White line indicates the cut.*

**Supplementary movie 12**: **Tracked PAI-$1^+$ cell interactions with macrophages between 48 - 65hpa.**
PAI-1:GFP (PAI-1:H2B-GFP, green) and macrophages (MFAP4:mCherryF, red) at the site of injury. *2-photon point laser scanning microscopy. 3D rendering of tail fin width. Time interval between volumes, 50 minutes. 17 hours 15 minutes timelapse duration. A - Anterior, V - Ventral, D - Dorsal, P - Posterior, N - Notochord. White line indicates the cut. Manual validation of Mov-It tracking.*

**Supplementary movie 13**: **PU.$1^+$ cell dynamics imaging between 0 - 24hpa at 2dpf.**
PU.1:GFP (magenta) and ubiquitous nuclear staining (EF1α:H2B-mCherry, gray) at the site of injury. *2-photon point laser scanning live microscopy. 3D rendering of tail fin width, single channels and merge. Time interval between volumes, 5 minutes. 23 hours 55 minutes timelapse duration. A - Anterior, V - Ventral, D - Dorsal, P - Posterior, N - Notochord. White line indicates the cut.*

**Supplementary movie 14**: **PU.$1^+$ cell dynamics imaging between 24 - 48hpa.**
PU.1:GFP (magenta) and ubiquitous nuclear staining (EF1α:H2B-mCherry, gray) at the site of injury. *2-photon point laser scanning live microscopy. 3D rendering of tail fin width, single channels and merge. Time interval between volumes, 5 minutes. 24 hours 55 minutes timelapse duration. A - Anterior, V - Ventral, D - Dorsal, P - Posterior, N - Notochord. White line indicates the cut.*

**Supplementary movie 15**: **PU.$1^+$ cell dynamics imaging between 48 - 70hpa.**
PU.1:GFP (magenta) and ubiquitous nuclear staining (EF1α:H2B-mCherry, gray) at the site of injury. *2-photon point laser scanning live microscopy. 3D rendering of tail fin width, single channels and merge. Time interval between volumes, 5 minutes. 21 hours 50 minutes timelapse duration. A - Anterior, V - Ventral, D - Dorsal, P - Posterior, N - Notochord. White line indicates the cut.*

**Supplementary movie 16**: **Fibronectin and col1a1 at the site of injury at the anterior field at 4dpf 48hpa.**
3D STED imaging of Fibronectin (red), col1a1 (orange) and nuclei (SPY505: cyan). *3D rendering of the extracellular matrix (ECM). Volume: 704 x 704 x 24. Voxel size: 0.032µm x 0.032 µm x 0.099 µm.*

**Supplementary movie 17**: **Fibronectin and col1a1 tubes at the site of injury at the anterior field at 4dpf 48hpa.**
Zoom of 3D STED imaging of Fibronectin (red), col1a1 (orange) and nuclei (SPY505: cyan). *3D rendering of the extracellular matrix (ECM). Volume: 300 x 300 x 24 pixels. Voxel size: 0.032 µm x 0.032 µm x 0.099 µm.*

**Supplementary movie 18**: **Fibronectin and col1a1 at the site of injury at the posterior field at 4dpf 48hpa.**
3D STED imaging of Fibronectin (red), col1a1 (orange) and nuclei (SPY505: cyan). *3D rendering of the extracellular matrix (ECM). Volume: 704 x 704 x 16 pixels. Voxel size: 0.032 µm x 0.032 µm x 0.099 µm.*

**Supplementary movie 19**: **Fibronectin and col1a1 at the site of injury at the anterior field at 5dpf 72hpa.**
3D STED imaging of Fibronectin (red), col1a1 (orange) and nuclei (SPY505: cyan). *3D rendering of the extracellular matrix (ECM). Volume: 704 x 704 x 11 pixels. Voxel size: 0.032 µm x 0.032 µm x 0.099 µm*

**Supplementary movie 20**: **Fibronectin and col1a1 at the site of injury at the posterior field at 5dpf 72hpa.**
3D STED imaging of Fibronectin (red), col1a1 (orange) and nuclei (SPY505: cyan). *3D rendering of the extracellular matrix (ECM). Volume: 704 x 704 x 17 pixels. Voxel size: 0.032 µm x 0.032 µm x 0.099 µm*

**Supplementary movie 21: Overview and zoom of col12a1a and col1a1 at the site of injury at the anterior and posterior field at 4dpf 48hpa.**
STED imaging of col12a1a (magenta), col1a1 (orange) and nuclei (SPY505: cyan). *3D rendering of the extracellular matrix (ECM). Volume: 3492 x 6617 x 41 pixels. Voxel size: 0.032 µm x 0.032 µm x 0.124 µm.*

**Supplementary movie 22**: **col12a1a and col1a1 at the site of injury at the anterior field at 5dpf 72hpa.**
3D STED imaging of col12a1a (magenta), col1a1 (orange) and nuclei (SPY505: cyan). *3D rendering of the extracellular matrix (ECM). Volume: 776 x 776 x 35 pixels. Voxel size: 0.032 µm x 0.032 µm x 0.099 µm.*

**Supplementary movie 23: col12a1a and col1a1 at the site of injury at the anterior field at 5dpf 72hpa.**
Zoom of 3D STED imaging of col12a1a (magenta), col1a1 (orange) and nuclei (SPY505: cyan). *3D rendering of the extracellular matrix (ECM). Volume: 300 x 300 x 35 pixels. Voxel size: 0.032 µm x 0.032 µm x 0.099 µm.*

**Supplementary movie 24**: **col12a1a and col1a1 at the site of injury at the posterior field at 5dpf 72hpa.**
3D STED imaging of col12a1a (magenta), col1a1 (orange) and nuclei (SPY505: cyan). *3D rendering of the extracellular matrix (ECM). Volume: 776 x 776 x 26 pixels. Voxel size: 0.032 µm x 0.032 µm x 0.099 µm.*

#### 3d+time imaging - 2-photon point laser scanning

Live imaging was performed as described in methods. Temperature was monitored at 27.5 °C. Zebrafish larvae were amputated at 2dpf. * indicates the dataset used to make representative movies.

##### Leukocyte dynamics during tail fin regeneration in Tg(MPEG:GFP-caax; LysDsRed)

| DataID | Onset of imaging | Duration | Timesteps | Δt | Volume size (pixel) | Volume size (µm) | Voxel size (µm) |
|---|---|---|---|---|---|---|---|
| **240927aA** | 25mpa | 20 hours 20 minutes | 0-490 | 2 minutes 30 seconds | 512 x 512 x 107 | 475 x 475 x 107 | 0.92 x 0.92 x 1.00 |
| **240930aA** | 20mpa | 21 hours 10 minutes | 0-507 | 2 minutes 30 seconds | 512 x 512 x 111 | 293 x 293 x 111 | 0.57 x 0.57 x 1.00 |
| **241007aB*** | 10mpa | 22 hours 55 minutes | 0-550 | 2 minutes 30 seconds | 512 x 512 x 101 | 462 x 462 x 100 | 0.90 x 0.90 x 0.99 |
| **240928aA** | 24hpa | 19 hours 40 minutes | 0-472 | 2 minutes 30 seconds | 512 x 512 x 107 | 432 x 432 x 112 | 0.84 x 0.84 x 1.04 |
| **240928aB** | 24hpa | 24 hours 30 minutes | 0-588 | 2 minutes 30 seconds | 512 x 512 x 101 | 462 x 462 x100 | 0.90 x 0.90 x 0.99 |
| **241001aA** | 24hpa | 25 hours 17.5 minutes | 0-607 | 2 minutes 30 seconds | 512 x 512 x 111 | 560 x 560 x 111 | 1.09 x 1.09 x 1.00 |
| **241001aB*** | 24hpa | 25 hours 20 minutes | 0-608 | 2 minutes 30 seconds | 512 x 512 x 109 | 462 x 462 x 108 | 0.90 x 0.90 x 0.99 |
| **240929aA** | 48hpa | 18 hours 55 minutes | 0-454 | 2 minutes 30 seconds | 512 x 512 x 107 | 432 x 432 x 112 | 0.84 x 0.84 x 1.04 |
| **240929aB** | 48hpa | 15 hours 40 minutes | 0-376 | 2 minutes 30 seconds | 512 x 512 x 105 | 462 x 462 x 104 | 0.90 x 0.90 x 0.99 |
| **241002aA** | 48hpa | 16 hours 5 minutes | 0-386 | 2 minutes 30 seconds | 512 x 512 x 97 | 560 x 560 x 113 | 1.09 x 1.09 x 1.17 |
| **241002aB*** | 48hpa | 22 hours 7.5 minutes | 0-531 | 2 minutes 30 seconds | 512 x 512 x 101 | 462 x 462 x 100 | 0.90 x 0.90 x 0.99 |

**Dynamics of activated fibroblasts after injury in Tg(PAI-1:H2B-GFP; MFAP4:mCherryF)**

| DataID | Onset of imaging | Duration | Timesteps | Δt | Image size (pixel) | Image size (µm) | Voxel size (µm) |
|---|---|---|---|---|---|---|---|
| **230730aA*** | 30mpa | 21 hours 40 minutes | 0-260 | 5 minutes | 512 x 512 x 225 | 448 x 448 x 226 | 0.87 x 0.87 x 1.00 |
| **230918aA** | 30mpa | 21 hours 40 minutes | 0-260 | 5 minutes | 512 x 512 x 199 | 294 x 294 x 199 | 0.57 x 0.57 x 1.00 |
| **230919aB** | 20mpa | 22 hours 30 minutes | 0-270 | 5 minutes | 512 x 512 x 204 | 316 x 316 x 204 | 0.61 x 0.61 x 1.00 |
| **230929aA** | 20mpa | 18 hours 20 minutes | 0-220 | 5 minutes | 512 x 512 x 210 | 313 x 313 x 210 | 0.61 x 0.61 x 1.00 |
| **230929aB** | 15mpa | 17 hours 30 minutes | 0-210 | 5 minutes | 512 x 512 x 208 | 343 x 343 x 208 | 0.67 x 0.67 x 1.00 |
| **231007aB** | 15mpa | 22 hours 30 minutes | 0-270 | 5 minutes | 512 x 512 x 196 | 462 x 462 x 196 | 0.90 x 0.90 x 1.00 |
| **230731aA** | 24hpa | 20 hours 0 minutes | 0-240 | 5 minutes | 512 x 512 x 209 | 378 x 378 x 209 | 0.73 x 0.73 x 1.00 |
| **230919aA** | 24hpa | 23 hours 20 minutes | 0-280 | 5 minutes | 512 x 512 x 210 | 385 x 385 x 210 | 0.75 x 0.75 x 1.00 |
| **230920aB** | 24hpa | 23 hours 20 minutes | 0-280 | 5 minutes | 512 x 512 x 176 | 420 x 420 x 176 | 0.82 x 0.82 x 1.00 |
| **230930aA*** | 24hpa | 23 hours 20 minutes | 0-280 | 5 minutes | 512 x 512 x 210 | 498 x 498 x 210 | 0.97 x 0.97 x 1.00 |
| **230930aB** | 24hpa | 20 hours 50 minutes | 0-250 | 5 minutes | 512 x 512 x 208 | 462 x 462 x 208 | 0.90 x 0.90 x 1.00 |
| **240511aB** | 24hpa | 25 hours 0 minutes | 0-300 | 5 minutes | 512 x 512 x 204 | 462 x 462 x 203 | 0.90 x 0.90 x 0.99 |
| **230722aA** | 48hpa | 13 hours 20 minutes | 0-160 | 5 minutes | 512 x 512 x 164 | 571 x 571 x 164 | 1.11 x 1.11 x 1.00 |
| **230722aB** | 48hpa | 10 hours 0 minutes | 0-120 | 5 minutes | 512 x 512 x 175 | 544 x 544 x 175 | 1.06 x 1.06 x 0.99 |
| **230920aA** | 48hpa | 21 hours 40 minutes | 0-260 | 5 minutes | 512 x 512 x 210 | 506 x 506 x 210 | 0.98 x 0.98 x 1.00 |
| **230921aB** | 48hpa | 15 hours 50 minutes | 0-190 | 5 minutes | 512 x 512 x 188 | 462 x 462 x 188 | 0.90 x 0.90 x 1.00 |
| **231001aB*** | 48hpa | 16 houes 40 minutes | 0-200 | 5 minutes | 512 x 512 x 208 | 462 x 462 x 208 | 0.90 x 0.90 x 1.00 |
| **231009aA** | 48hpa | 10 hours 50 minutes | 0-130 | 5 minutes | 512 x 512 x 192 | 525 x 525 x 201 | 1.02 x 1.02 x 1.04 |
| **231009aB** | 48hpa | 11 hours 40 minutes | 0-140 | 5 minutes | 512 x 512 x 196 | 462 x 462 x 196 | 0.90 x 0.90 x 1.00 |
| **240512aB** | 48hpa | 22 hours 30 minutes | 0-270 | 5 minutes | 512 x 512 x 204 | 462 x 462 x 203 | 0.90 x 0.90 x 0.99 |

**Dynamics of PU.1$^{+}$ cells during tail fin regeneration and transient fibrosis in Tg(spi1b-GFP; EF1α:H2B-mCherry)**

| DataID | Onset of imaging | Duration | Timesteps | Δt | Image size (pixel) | Image size (μm) | Voxel size (μm) |
| --- | --- | --- | --- | --- | --- | --- | --- |
| **230805aA*** | 20mpa | 24 hours | 0-288 | 5 minutes | 512 x 512 x 214 | 301 x 301 x 215 | 0.58 x 0.58 x 1.00 |
| **230805aB** | 20mpa | 24 hours | 0-288 | 5 minutes | 512 x 512 x 193 | 348 x 348 x 192 | 0.68 x 0.68 x 0.99 |
| **231202aB** | 30mpa | 27 hours | 0-324 | 5 minutes | 512 x 512 x 148 | 330 x 330 x 147 | 0.64 x 0.64 x 0.99 |
| **230724aB** | 24hpa | 14 hours 45 minutes | 0-177 | 5 minutes | 512 x 512 x 168 | 462 x 462 x 167 | 0.90 x 0.90 x 0.99 |
| **230806aA*** | 24hpa | 25 hours 25 minutes | 0-305 | 5 minutes | 512 x 512 x 228 | 435 x 435 x 229 | 0.85 x 0.85 x 1.00 |
| **230806aB** | 24hpa | 12 hours 25 minutes | 0-149 | 5 minutes | 512 x 512 x 228 | 462 x 462 x 227 | 0.90 x 0.90 x 0.99 |
| **231017aB** | 24hpa | 21 hours 30 minutes | 0-258 | 5 minutes | 512 x 512 x 196 | 429 x 429 x 195 | 0.83 x 0.83 x 0.99 |
| **230807aB** | 48hpa | 10 hours 0 minutes | 0-120 | 5 minutes | 512 x 512 x 216 | 462 x 462 x 215 | 0.90 x 0.90 x 0.99 |
| **231126aB** | 48hpa | 21 hours 55 minutes | 0-263 | 5 minutes | 512 x 512 x 192 | 389 x 389 x 191 | 0.76 x 0.76 x 0.99 |
| **231204aB*** | 48hpa | 22 hours 10 minutes | 0-266 | 5 minutes | 512 x 512 x 148 | 412 x 412 x 147 | 0.80 x 0.80 x 0.99 |
